# Scale-dependent recruitment of neuronal activity in prefrontal and visual cortex under patterned optogenetic perturbation

**DOI:** 10.64898/2026.12.24.776609

**Authors:** Kengo Takahashi, Samuel Pontes Quero, Davide Benedetti, Toon Brouwer, Jun-Ying Wang, Gerjan Huis in ‘t Veld, Yadin Orenstein, Cyriel M.A. Pennartz, Rafael Yuste, Umberto Olcese

## Abstract

Perceptual decision-making relies on dynamic interactions between distributed cortical regions, including the visual cortex and higher-order cortical areas. To understand the neural mechanisms underlying these processes, it is essential to examine causal relationships between functionally defined neural populations and their contributions to behavior. However, selectively manipulating large-scale cortical networks remains challenging due to the limited availability of approaches that enable flexible perturbation of functionally identified regions across the whole cortical surface. The approaches that do so rely on custom optical designs and dedicated control hardware, placing them beyond the reach of laboratories without substantial optical resources. To address this challenge, we developed an integrated experimental platform combining widefield calcium imaging, patterned optogenetics with a raster-scanning laser projector, and behavioral monitoring in head-fixed mice. Using this platform, we identified visually responsive cortical regions through functional calcium imaging and used the resulting response maps directly as illumination masks, so that the light matched the shape of each functionally identified region (or its complement), and the same mask could be reapplied across sessions. We characterized the spatial and temporal properties of patterned illumination, validated optogenetic excitation and inhibition through electrophysiological recordings, and illustrated which neuroscientific questions this approach makes accessible that standard fiber-based optogenetics does not. By varying illumination spot diameter, we studied how the size of the optogenetically-driven area varies as a function of the targeted region. Illumination of the primary visual cortex (V1) produced widespread calcium responses extending into higher visual areas, whereas illumination of the prefrontal cortex (PFC) produced predominantly localized responses, despite matched illumination diameters and comparable local response amplitudes. These findings demonstrate that the spatial extent of optogenetically evoked cortical activity depends not only on illumination geometry but also on the properties of the targeted cortical region. Together, our platform provides a flexible approach for investigating the functional organization and causal contributions of distributed cortical networks during behavior, assembled without specialized photostimulation hardware and therefore accessible to laboratories without such resources.

## Introduction

Understanding how sensory information is transformed into perceptual decisions requires investigating interactions between neuronal populations distributed across multiple cortical regions^1,2^. Recent advances in large-scale neural recording techniques, including widefield calcium imaging and high-density electrophysiology, have enabled simultaneous monitoring of neural activity across cortical regions during sensory processing and decision-making^2–5^. However, identifying cortical regions that respond to specific sensory stimuli does not necessarily establish their causal contributions to the distributed network interactions that underlie perceptual decisions^4,6–8^. Addressing this limitation requires experimental approaches that combine large-scale neural recordings with targeted manipulation of functionally defined cortical regions.

Previous studies using optogenetic manipulation have demonstrated that the contribution of individual cortical regions to perception and decision-making depends on the specific task demands, sensory conditions, and timing of neural activity^4,9,10^. However, conventional optogenetic approaches such as optical fibers and galvanometric laser-scanning optogenetics are generally restricted to predefined illumination locations and geometries, limiting their ability to target irregularly shaped cortical regions^6,9,11–13^. Combining optogenetic perturbations with simultaneous widefield calcium imaging or other methodologies for functional imaging enables investigations of how spatially-limited and functionally-defined neural manipulations influence distributed cortical networks^12,14,15^. Nevertheless, integrating functional identification of stimulus-responsive cortical regions with patterned optogenetic manipulation remains technically challenging, particularly when illumination patterns are designed to reproduce the irregular spatial geometry of the identified responses and require precise alignment with the corresponding cortical regions across experimental sessions^16,17^. Recent developments in patterned optogenetics, including programmable stimulation patterns across cortical areas^14,18–21^, are finally beginning to offer a solution to the aforementioned challenges. These approaches commonly employ digital micromirror devices (DMDs), which enable the generation of complex illumination patterns but often require dedicated light sources, additional optical components, and specialized control hardware^14,19–21^. Their cost and the expertise needed to align and maintain them therefore limit the applicability of such approaches to highly specialized labs. In contrast, commercially available laser-scanning projectors integrate RGB laser sources and spatial pattern generation into a single device, that can be controlled like any normal screen or projectors, and provide a compact and relatively simple approach to implementing large-field patterned optogenetics alongside widefield calcium imaging and behavioral monitoring.

Here, we leveraged this technology to develop an integrated experimental platform combining widefield calcium imaging, projector-based patterned optogenetics, behavioral monitoring, and electrophysiological recording capabilities in head-fixed mice. Building upon our previously developed methodology to enable large-scale optical access to cortical circuits via transparent and flexible polydimethylsiloxane (PDMS) cranial windows^22^, the platform provides long-term, cortex-wide optical access for neural imaging and manipulation. A key feature of our platform is the ability to identify functionally responsive cortical regions using widefield calcium imaging and subsequently generate corresponding illumination patterns that match the irregular spatial geometry of the identified activity in optogenetic manipulation. Specifically, we mapped visually responsive cortical regions using Gabor-patch stimuli presented at different visual field locations and generated corresponding binary illumination masks that preserved the spatial shapes of these functional response patterns. Through a novel multistep spatial registration pipeline that we developed, these masks were aligned with the projector’s field of view across experimental sessions, enabling patterned optogenetic illumination of the corresponding irregularly shaped cortical regions rather than relying on predefined illumination patterns. We further characterized the spatial and temporal properties of patterned illumination and validated optogenetic inhibition through electrophysiological recordings and behavioral experiments.

Using this platform, we further investigated how illumination diameter and cortical location influence the spatial extent of optogenetically evoked neuronal responses. Previous studies demonstrated that optogenetic stimulation can recruit cortical activity beyond the illuminated region^14^. However, how the spatial extent of evoked cortical activity changes with illumination size, and whether this relationship differs between cortical regions, remains poorly understood. Here, we systematically compared cortical responses during stimulation of the prefrontal cortex (PFC) and primary visual cortex (V1) using illumination diameters ranging from 50 to 500 μm. We found that increasing illumination diameter produced markedly different spatial response patterns between the two cortical regions. Whereas PFC illumination produced predominantly localized neuronal responses even at larger illumination diameters, V1 illumination evoked widespread activity extending into higher visual areas at larger illumination diameters, despite comparable local peak ΔF/F amplitudes. These findings demonstrate that the spatial extent of optogenetically evoked cortical activity depends not only on illumination diameter but also on the targeted cortical region. Together, our study establishes a flexible experimental platform linking functional identification of cortical regions with spatially matched patterned optogenetic manipulation, while revealing region-dependent differences in the spatial recruitment of cortical activity.

## Results

### Integrated optical pathway for simultaneous widefield calcium imaging and patterned optogenetic manipulations

To interrogate functionally defined cortical networks causally during behavior, we developed a platform combining widefield calcium imaging with spatially precise optogenetic manipulation (Fig. 1a). The system is capable of perturbing large-scale cortical activity in head-fixed mice. While designed for visual decision-making tasks, it can be rapidly adapted to other sensory modalities. In our configuration, mice were positioned in front of two screens on which visual stimuli were presented, while cortical activity was recorded through a transparent PDMS cranial window using widefield calcium imaging to identify regions responsive to sensory stimuli (Fig. 1b).

**Figure 1.**
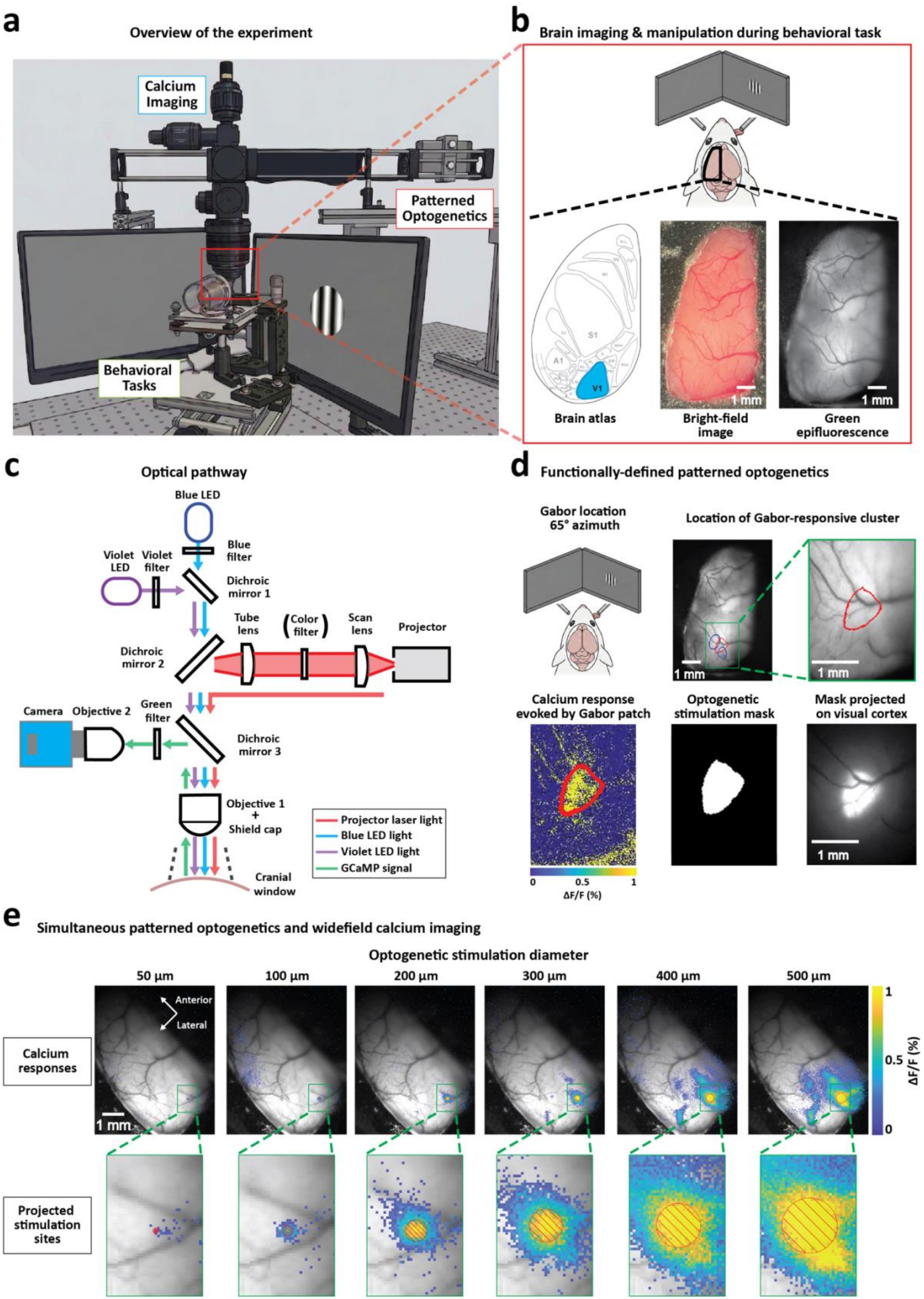
Integrated platform for widefield calcium imaging and patterned optogenetic manipulation during behavior in head-fixed mice. **a)** Overview of the experimental setup, combining widefield calcium imaging, projector-based patterned optogenetic stimulation, and the monitors used for visual stimulus presentation and behavioral tasks. The boxed region is enlarged in (*b*). **b)** Brain imaging and manipulation during the behavioral task. Top: head-fixed preparation during visual task performance, with the stimulus monitors and lick spouts. Bottom, from left: reference brain atlas with V1 highlighted in blue; in vivo image of the dorsal cortex through the PDMS cranial window; corresponding widefield camera view. **c)** Optical pathway. Blue and violet LEDs provide light excitation for epifluorescence and for the hemodynamic reference, and are combined by dichroic mirror 1. Projector light passes through the scan lens, an optional color filter and the tube lens, and is combined with the imaging illumination by dichroic mirror 2. Dichroic mirror 3 transmits the combined illumination through objective 1 towards the cortex and reflects green GCaMP fluorescence through the emission filter and objective 2 to the camera. A shield cap on objective 1 blocks stray light. Colors indicate the four light paths, as shown in the key. **d)** Patterned optogenetic stimulation derived from calcium imaging. Top left: Gabor patch presented at 65° azimuth. Top right: location of the Gabor-responsive clusters for Gabor patches at 35° (blue, upper left), 65° (red) and 95° (blue, lower right) azimuth, outlined on the camera view (see Supplementary Fig. 3), with the boxed region enlarged to show the 65° cluster (red). Bottom, from left: calcium response map evoked by the Gabor patch, with the selected region outlined in red; binary mask generated from that region; the mask projected onto the visual cortex. e) Simultaneous patterned optogenetic stimulation and widefield calcium imaging for circular spots of 50 to 500 μm diameter. Top: calcium responses (ΔF/F) across the imaging field. Bottom: enlargements of the boxed regions, with the projected stimulation site outlined in red. Scale bars, 1 mm.

To achieve simultaneous calcium imaging and patterned optogenetic stimulation, we integrated four optical pathways: blue and violet excitation for calcium imaging, patterned optogenetic illumination, and fluorescence collection for detection of the GCaMP signal (Fig. 1c, Fig. 2b). The imaging pathway was adapted from a previously described system^23^, in which blue LED light excites GCaMP and violet LED light provides a reference signal for post hoc correction of hemodynamic and other fluorescence-independent fluctuations (Fig. 2b). Because all four pathways share a single objective lens, they have to be combined onto one optical axis and separated by wavelength. This requires one dichroic mirror at each junction (Fig. 1c, Fig. 2b, Supplementary Fig. 1): dichroic mirror 1 combines the blue and violet illumination, dichroic mirror 2 adds the longer-wavelength projector light, and dichroic mirror 3 transmits the combined illumination towards the cortex while reflecting green GCaMP fluorescence towards the camera. The choice of dichroic mirror 3 was critical, since the dichroic used in the previously described imaging system^23^ would have prevented longer-wavelength illumination from reaching the cortex. The projection pathway itself comprises the projector, a scan lens, an optional color filter and a tube lens. The positions of the projector and relay lenses were adjusted to align the focal planes of the projection and imaging pathways. Filters and dichroic mirrors can be exchanged to accommodate other combinations of imaging and stimulation wavelengths. The complete layout, with all component models and the distances between them, is provided in Supplementary Fig. 1-2. A flexible shield cap attached to the objective minimized stray optogenetic light reaching the animal’s eyes while preserving optical access to the cranial window (Fig. 1c, Fig. 2b). This was necessary because optogenetic illumination coincided with stimulus onset and could otherwise have acted as an unintended visual cue^24^, unlike the imaging LEDs, which remained on throughout the trial.

**Figure 2.**
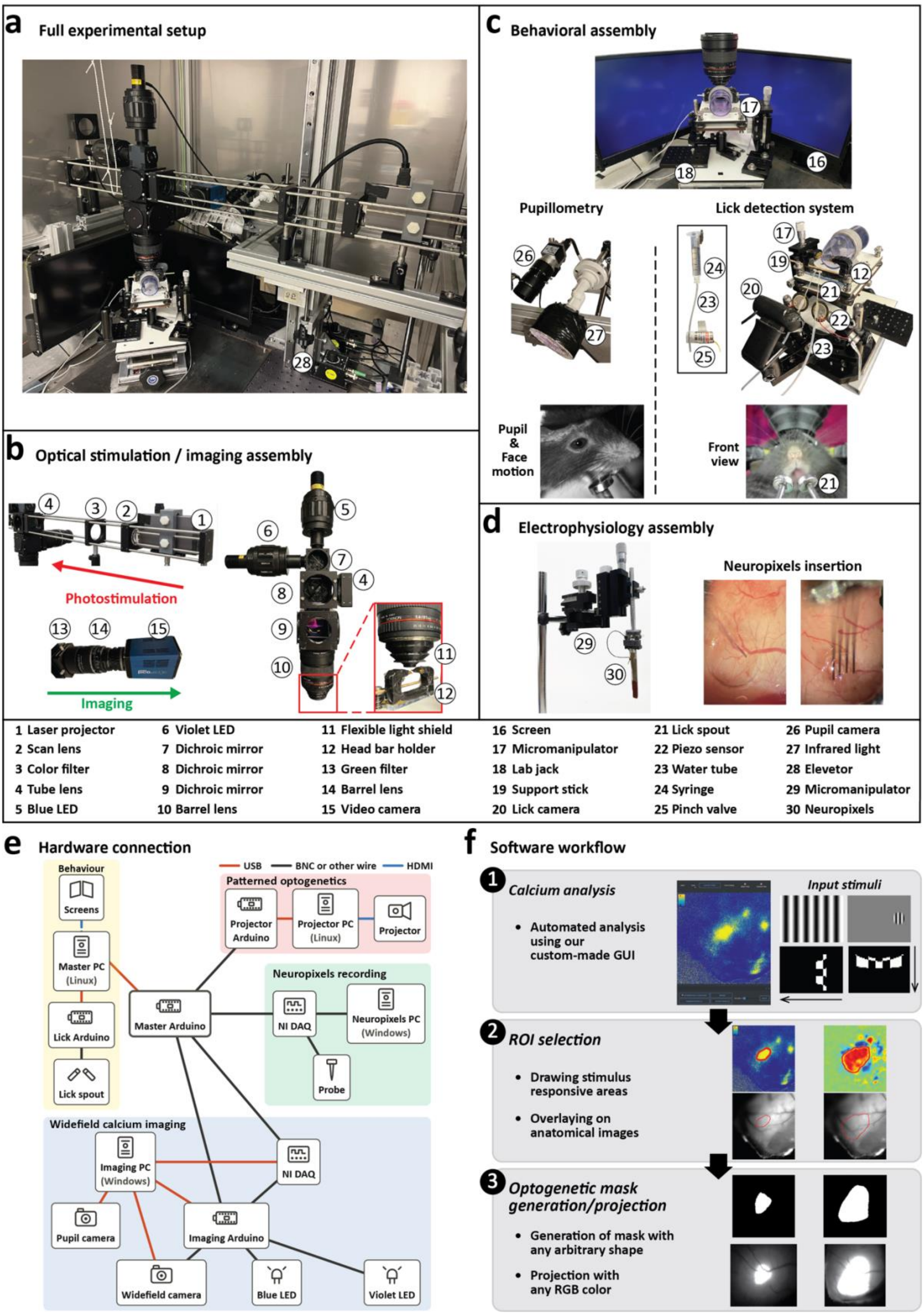
Integrated platform for widefield calcium imaging, patterned optogenetic stimulation, behavioral monitoring, and multimodal synchronization. **a)** Full experimental setup integrating widefield calcium imaging, projection-based patterned optogenetic stimulation, behavioral monitoring, and electrophysiological recording capabilities. The system combines optical stimulation and imaging pathways with behavioral monitoring components in a unified experimental setup. **b)** Optical assembly for widefield calcium imaging and patterned optogenetic stimulation. Patterned optogenetic stimulation was delivered using a digital projector (1) coupled to a scan lens (2), interchangeable color filter (3), and tube lens (4) for collimation and focusing of projected stimulation patterns onto the cortical surface. Excitation light for calcium imaging and hemodynamic correction was provided by blue (5) and violet (6) LED sources, respectively. Dichroic mirrors (7–9) spectrally separated excitation, stimulation, and emission pathways. Cortical fluorescence was collected through a barrel lens (10), protected by a flexible light shield (11), and imaged in the head-bar holder assembly (12). Fluorescence emission passed through a green emission filter (13) and imaging barrel lens (14) before acquisition by the widefield imaging camera (15). **c)** Behavioral assembly for head-fixed visual task performance and pupillometry. Visual stimuli were presented on monitors, each positioned in front of one of the animal’s eyes (16). The lick detection assembly consisted of a micromanipulator (17), lab jack (18), hand holder (19), lick camera (20), lick spouts (21), piezoelectric lick sensors (22), and reward water tubing (23), syringe (24), and solenoid valves (25). Licking responses were detected mechanically through piezoelectric sensors and used for real-time behavioral monitoring and reward delivery with high temporal resolution detection. Simultaneous pupillometry was performed using an infrared-sensitive pupil camera (26) and infrared illumination source (27). An infrared-sensitive pupil imaging system enabled simultaneous monitoring of pupil dynamics and facial movements without introducing visible light contamination into the imaging environment. **d)** Electrophysiology assembly for Neuropixels recordings. A micromanipulator (29) was used for precise positioning and insertion of the Neuropixels probe (30) into the cortex. The left and right images show representative examples of Neuropixels 1.0 and Neuropixels 2.0 probe insertions, respectively. **e)** Hardware synchronization and electronic integration architecture. Imaging acquisition, patterned optogenetic stimulation, lick detection, reward delivery, pupil monitoring, LED illumination, and Neuropixels electrophysiology recordings were synchronized through interconnected Arduino microcontrollers, NI-DAQ devices, and Linux- and Windows-based acquisition workstations communicating through USB, HDMI, and BNC connections. **f)** Software workflow for activity-guided patterned optogenetic stimulation. Calcium imaging data were processed using a custom graphical user interface to identify stimulus-responsive cortical activity patterns through retinotopic mapping or Gabor mapping. Functionally-defined regions of interest were manually selected and converted into binary optogenetic stimulation masks. ROI boundaries were overlaid onto anatomical cortical images for spatial registration. Generated masks were subsequently projected onto the cortical surface to enable targeted optogenetic perturbation of functionally defined cortical regions during ongoing behavior.

We validated the integrated optical pathway by running experiments focused on the visual cortex (Fig. 1b,d), although the targeted cortical region can be changed as needed. To identify functionally defined regions, we presented a Gabor patch (10° diameter) to GCaMP6f-expressing mice (Rasgrf2-dCre × Ai148D) and mapped visually evoked activity across the dorsal cortex (Fig. 1d). Overlaying the response maps for Gabor patches at 35°, 65° and 95° azimuthal offset in the right visual field confirmed their retinotopic separation (Supplementary Fig. 3). From these maps, we selected a stimulus-responsive region of interest and generated a corresponding binary mask (Fig. 1d), which specified the area to be illuminated by the projector, enabling selective manipulation of cortical activity patterns defined by their functional responses.

We next performed widefield calcium imaging during optogenetic stimulation in GCaMP6f-expressing mice that also expressed the red-shifted excitatory opsin Chrimson, following cortical injection of AAV9-CaMKIIα-ChrimsonR-mScarlet-Kv2.1. Varying the diameter of the stimulation pattern from 50 to 500 μm produced progressively broader calcium responses around the targeted region (Fig. 1e), demonstrating that the spatial extent of cortical activation could be controlled by adjusting the projected pattern. Together, these results establish a flexible experimental framework for closed-loop causal investigation of cortical activity patterns, defined by their functional responses rather than via predefined illumination geometries imposed by conventional optical stimulation.

### Integrated hardware and software architecture

The platform combines the optical assembly described above with behavioral monitoring, electrophysiological recording and synchronized hardware and software control (Fig. 2a). Component models, software and reagents are listed in Supplementary Tables 1–4, and the full optical layout is presented in Fig. 2b and Supplementary Fig. 1-2. For patterned photostimulation, a digital laser projector serves as a spatially programmable illumination source (Fig. 2b), projecting arbitrary patterns directly onto the cortical surface. We used a micro-electromechanical system (MEMS)-based laser projector (MP-CL1A, Sony), but other MEMS laser projectors that combine RGB laser sources with a focus-free projection geometry, such as the AnyBeam (Nebra) or the Mimono portable projector, can also be used. The projected image is collimated by a scan lens and relayed by a tube lens onto the cortical surface through the shared optical axis (Fig. 2b, Supplementary Fig. 1-2). The spacing between projector, relay lenses and cranial window sets both the focal plane and the size of the projected field, which has to be large enough to encompass the cortical region of interest (here the whole visual cortex) while remaining confined enough to avoid lowering the irradiance at the target. These distances therefore have to be adjusted based on the required configuration (Supplementary Fig. 1).

Beneath the optical system, the behavioral assembly supports head-fixed task performance (Fig. 2c): mice can be trained to perform, for example, a visual discrimination task with stimuli presented on two monitors, reporting their decisions by directional licking aimed at dual spouts coupled to piezoelectric sensors, with reward delivered through solenoid-controlled water tubes (Fig. 2c; see Methods). Although the configuration shown here implements a visually guided licking task, the system is compatible with other sensory modalities and paradigms, such as auditory and multisensory tasks^10^, and the behavioral assembly can be replaced by other head-fixed configurations, such as the standardized rig of the International Brain Laboratory^5^ or a virtual-reality setup^7^, without changing the optical pathway. An infrared-sensitive camera (Fig. 2c) monitors pupil dynamics and facial movements without introducing visible light. The same architecture can also integrate Neuropixels electrophysiology recordings (Fig. 2d, Supplementary Fig. 2).

All components (imaging, illumination, behavior, etc.) are synchronized through a unified control architecture built around open-source hardware and software (Fig. 2e, Supplementary Fig. 2; see Methods): a Master computer running GNU Octave and Psychtoolbox-3 controls the task and visual stimuli; a Projector computer drives the projector through HDMI connectivity; an Imaging computer runs WidefieldImager^23^; dedicated Arduinos distribute trial, stimulus and illumination triggers. To support activity-guided experiments, we also developed a custom Python graphical user interface that runs on the Imaging computer, so that stimulation masks can be generated within an ongoing experimental session (Fig. 2f, Supplementary Fig. 4): stimulus-evoked activity maps are computed automatically, the user outlines the responsive regions, and these outlines are converted into binary masks. All custom control, acquisition, analysis code and materials are available in an online repository (see Data and code availability).

### Registration pipeline for integrating widefield calcium imaging with optogenetic stimulation

To target functionally defined cortical regions reproducibly across imaging sessions and experimental modalities, we developed a multi-step image registration pipeline, implemented in a custom Python script (Fig. 3; see Methods). To account for inter-session variability in brain positioning, images acquired on different days are first aligned using manually selected vascular landmarks and 2D affine transformations, generating a common anatomical reference across sessions (Fig. 3a). Functional maps recorded within a region of interest are placed into the full field of view by a further affine registration (Fig. 3b). On the day of the optogenetic experiment, a software-generated calibration grid is first projected onto a flat white surface and photographed with the widefield camera, therefore establishing the transformation between camera and projector coordinates (Fig. 3c, Supplementary Fig. 5). The cortex is then illuminated with the entire projector field of view to determine cortical coverage and provide an anatomical reference for that experimental day – centered in our experiments on the posterior cortex, including V1 (Fig 3c, bottom right). Registering this reference image to the earlier functional maps brings them into projector space (Fig. 3d), where they are converted into binary masks that can be projected onto the cortical surface, thus allowing selective illumination of functionally defined areas (Fig. 3e, f). Projector color channels are selected according to the excitation spectrum of the opsin being used, and light intensity is set through the corresponding 8-bit RGB channel values.

**Figure 3.**
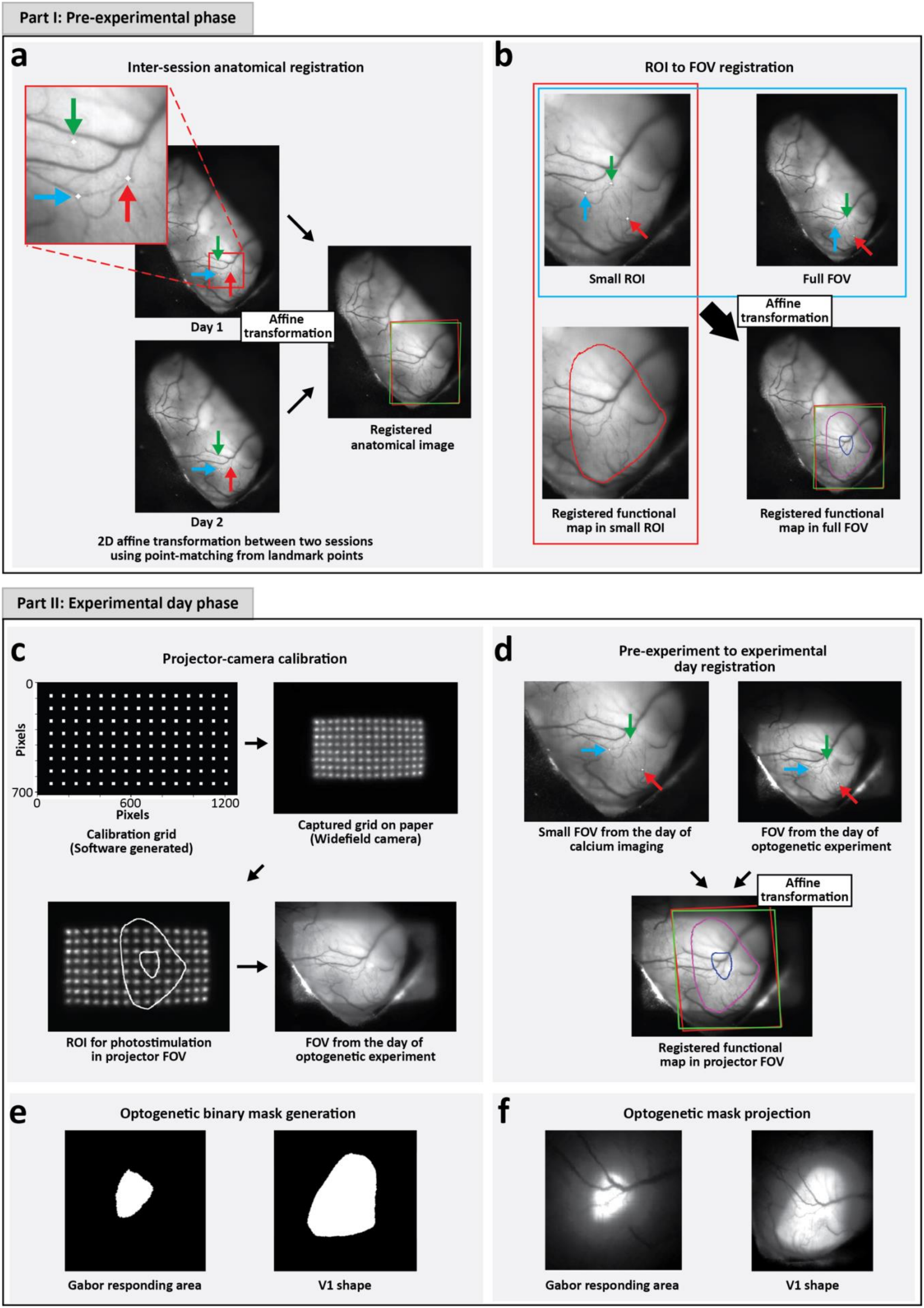
Registration pipeline for integrating widefield calcium imaging with patterned optogenetic stimulation. **a)** Inter-session anatomical registration across imaging days using cortical vascular landmarks. Surface vasculature images acquired on different imaging days were aligned by manually selecting three corresponding landmark points respectively in each image (Colored arrows) and then using a 2D affine transformation. The transformed image generated a registered anatomical reference across sessions (Right). Colored rectangles indicate the corresponding regions before and after registration. **b)** Registration between a small functional imaging region of interest (ROI) (Top left) and the full field of view (FOV) (Top right). Functional calcium imaging was performed within a smaller ROI to reduce dataset size (Bottom left). The ROI image was aligned to the full-FOV anatomical image using 2D affine transformation based on corresponding vascular landmarks (Colored arrows). A functional map obtained within the ROI were thereby localized within the larger cortical imaging field (Bottom right). Colored contours indicate transformed functional regions after registration. **c)** Calibration of spatial correspondence between the projector and the widefield imaging system. A software-generated calibration grid was projected onto a planar white surface (Top left) and captured by the widefield camera (Top right) to establish pixel-wise mapping between projector coordinates and imaging coordinates. The calibrated projector FOV was then registered to the cortical imaging FOV acquired from the function calcium imaging (Bottom left). White contours indicate an illuminate region defined within projector space (Bottom left). How well the full FOV fit in the posterior part of in-vivo brain could then be evaluated (Bottom right). **d)** Registration between pre-experimental calcium imaging data and the experimental-day optogenetic configuration. A cortical reference image acquired on the optogenetic experimental day was aligned to the previously registered calcium imaging dataset using corresponding vascular landmarks (Colored arrows) and a 2D affine transformation. This procedure enabled transfer of functional maps from calcium imaging space into projector space (Bottom). Green and red rectangles indicate the borders of the calcium imaging FOV and the experimental-day FOV, respectively, both warped by the affine transformation. Colored contours represent transformed functional regions overlaid onto the experimental-day cortical image (magenta, V1; blue, Gabor-responsive cluster). **e)** Generation of binary masks for patterned optogenetic stimulation. Functionally-defined cortical regions identified from calcium imaging data were converted into binary masks, in which stimulated regions were assigned a value of 1 and non-stimulated regions a value of 0. Example masks are shown for a Gabor-responsive cortical region and full V1 boundary (left and right, respectively). **f)** Example patterned optogenetic stimulation projected onto the cortical surface following spatial registration and mask transformation. Illumination patterns corresponding to the generated binary masks were projected onto the cortex to enable spatially targeted optogenetic stimulation.

### Spatiotemporal characterization and calibration of patterned illumination

To evaluate the spatial precision of patterned illumination, we generated circular masks with diameters of 100, 200, 300, and 500 μm, as well as more complex biologically-relevant patterns corresponding to a Gabor-responsive cortical area and to the shape of V1 (Fig. 4a, top). These were projected first onto a calibration scale (Fig. 4a, middle) and then *in vivo* onto the cortical surface (Fig. 4a, bottom). Across all the tested patterns, the projected illumination reproduced the geometry of the original masks, demonstrating that the system can reliably deliver both circular and irregularly shaped patterns onto the brain surface.

**Figure 4.**
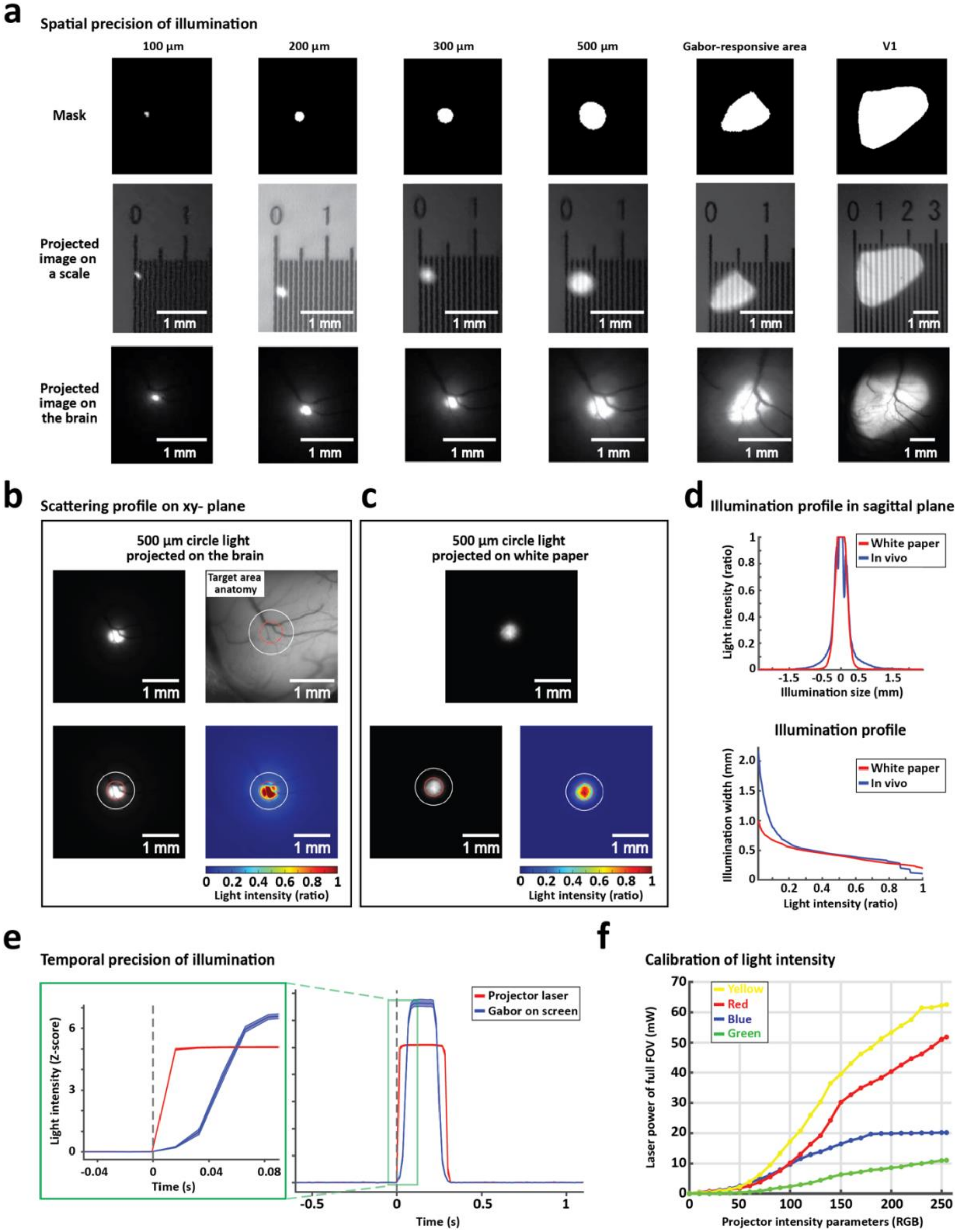
Spatial and temporal characterization of projector-based patterned optogenetic stimulation. **a)** Spatial precision of patterned illumination. **Top row**: illumination masks consisting of 100, 200, 300, and 500 μm circular patterns, a Gabor-responsive area pattern, and a V1-shaped stimulation pattern. **Middle row**: projected illumination patterns measured on a calibration scale. **Bottom row**: corresponding illumination patterns projected onto the cortical surface in vivo. All white scale bars: 1 mm. **b)** Quantification of illumination scattering in the xy-plane for 500 μm circular illumination projected onto the brain surface. **Top left**: representative projected illumination image. **Top right**: anatomy of the target area. Red circles indicate the intended 500 μm stimulation area, and white circles indicate a 1000 μm reference boundary. **Bottom left**: representative projected illumination image overlaid with the red and white circles. **Bottom right**: heatmap visualization of normalized light intensity. All scale bars: 1 mm. **c)** Same as b, but for 500 μm circular illumination projected onto white paper (without the target area anatomy). **d)** Quantification of illumination spread. Top: normalized light intensity plotted as a function of distance from the center of illumination for white paper (red) and in vivo brain tissue (blue). Bottom: illumination width measured across normalized intensity levels. For each intensity value, the width was calculated as the lateral distance between the left and right positions corresponding to that intensity in the spatial intensity profile shown above. **e)** Temporal precision of projector-based illumination. The timing of projector laser output relative to Gabor-pattern presentation was measured using a widefield camera. **Left**: Expanded view of illumination onset (boxed region on the right) demonstrating frame-level temporal differences between projector laser output and visual stimulus presentation. **Right**: Mean light intensity of the projector laser (red) and the displayed Gabor stimulus (blue) during the 200-ms stimulus presentation, averaged across n = 106 stimulation epochs; shaded bands indicate the ± SEM across epochs. Because the projector operated at 60 Hz, temporal control of illumination was achieved with frame-level precision (∼16.7 ms resolution). **f)** Calibration of projector intensity and optical output power. The graph shows the relationship between the projector RGB intensity value and the measured laser power at the full field of view, for each color channel (yellow, red, blue and green). Optical power increased monotonically with projector intensity and reached a maximum output of ∼62 mW (yellow), ∼52 mW (red), ∼20 mW (blue) and ∼11 mW (green).

We next characterized the spatial spread of projected illumination. A circular pattern of 500 μm diameter was projected onto either the cortical surface *in vivo* or white paper as a reference substrate, and the resulting illumination profile was measured with the widefield camera (Fig. 4b,c). On both surfaces, the highest intensity was concentrated near the center of the stimulation area, while scattered light outside the target region remained substantially weaker than the peak, and heatmaps of the normalized intensity distribution revealed a slightly wider spread *in vivo* than on white paper (Fig. 4b,c, bottom right). To quantify these differences, we extracted one-dimensional intensity profiles of the camera-recorded light intensity across the midline of the illumination spot (Fig. 4d, top). On both substrates, the intensity peaked at the center and decreased rapidly with distance, reaching approximately 20% of the peak near the boundary of the illuminated 500 μm diameter. We then measured the width of the illumination profile at different intensity levels (Fig. 4d, bottom). The full width at half maximum intensity was 0.401 mm on white paper and 0.413 mm in vivo (ratio, 1.03), indicating a nearly identical bright core for both surfaces. At 5% of maximum intensity, however, the illumination diameter was 0.755 mm on white paper and 1.357 mm *in vivo* (ratio, 1.80). The central profile was therefore largely comparable between conditions, whereas the low-intensity peripheral spread was broader *in vivo*, something possibly explained by additional photon diffusion within biological tissue described in modeling studies^25^.

We next examined the temporal precision of projector-based illumination, relative to visual stimulus presentation. A Gabor patch was presented for 200ms while projector illumination was programmed to cover the entire presentation period. The visual stimulus was presented on the monitor directly by the master computer through an HDMI connection, while the projector computer began illumination upon receiving a transistor–transistor logic (TTL) trigger from the master Arduino, something that should not introduce delays longer than, at most, a few milliseconds. Both the monitor and the projector ran at 60 Hz, so each could present an image only once every 16.7 ms. Because these updates were independent, optogenetic illumination and visual stimulus could end up being offset by less than one frame, although in a direction we could not predict: either could fall at an arbitrary point within one 16.7 ms window relative to the other. To prevent optogenetic illumination from trailing visual stimulation, we therefore started illumination 1-2 frames before visual stimulus onset and ended it 1-2 frames after offset. Alignment was measured by imaging the projected light and the visual stimulus with the widefield camera, and we verified that the onset of the projected light consistently preceded the visual stimulus by 1-2 frames (Fig. 4e).

Finally, we calibrated software-controlled projector intensity against delivered optical power (Fig. 4f). Power increased monotonically, and over most of its range approximately linearly, as a function of projector RGB intensity values. Illumination power can therefore be set over a wide range through a simple, predictable mapping. These powers were measured within the setup, downstream of the dichroic mirrors, rather than at the direct output of the projector. The maximum optical power, measured over the full field of view, was 51.7 mW for red, 20.2 mW for blue, 11.1 mW for green and 62.6 mW for yellow. The differences between channels reflect the transmission of the third dichroic mirror, which removes most of the green emission and part of the short-wavelength end of the blue (Supplementary Fig. 1b). Yellow is not one of the projector’s three laser lines but is produced by simultaneous red and green emission, so its output is approximately the sum of the two channels. Any other color can be generated in the same way by setting the three RGB values, so the available illumination is not restricted to the three laser lines. The absolute output depends on the RGB values selected, whereas the power density is in turn set by the magnification of the relay optics.

### Patterned optogenetic inactivation effectively modulates neuronal activity and behavior

To characterize the spatial distribution of illumination within cortical tissue, we first modeled photon propagation using Monte Carlo simulations, which predict photon trajectories while accounting for tissue scattering and absorption^25–27^. We compared light delivery from a conventional optical fiber (200 μm diameter, NA = 0.5) with projector-based illumination at the same nominal spot diameter. In air, light from the fiber diverged with distance because of its cone-shaped emission profile (Fig. 5a, left), whereas projector-based illumination remained collimated owing to the tube and scan relay lenses (Fig. 5a, middle left). Because the beam does not diverge, the size of the illuminated region does not depend on the distance between the optics and the cortex, which allows it to be controlled more reliably than with a fiber. When tissue scattering was incorporated (anisotropy factor, g = 0.9), both methods exhibited comparable lateral spreading and attenuation with depth (Fig. 5a, right). Both approaches maintained irradiance exceeding 0.1 mW/mm², the threshold typically required to activate the commonly used inhibitory opsin stGtACR2^28^, down to approximately 600 μm for a power density at the cortical surface of 1.62 mW/mm². These simulations therefore predict that projector-based illumination is sufficient to drive opsin-mediated inhibition across most of the depth of the mouse cortex, including infragranular layers.

**Figure 5.**
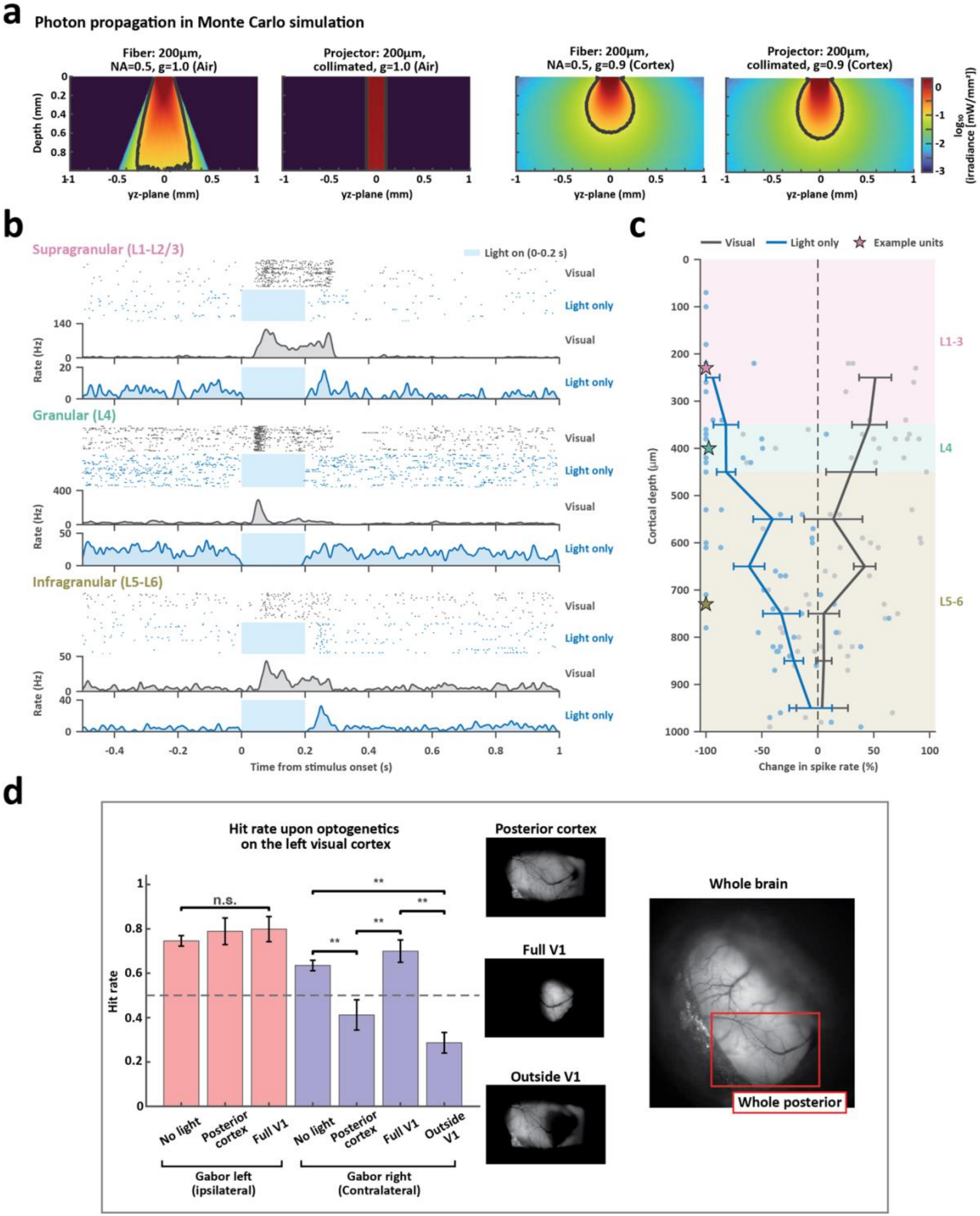
Modeling of light propagation and validation of patterned optogenetic inhibition. **a)** Monte Carlo simulation of photon propagation from a conventional optical fiber and from projector-based collimated illumination. The two left panels show light propagation in air (anisotropy factor g = 1.0). Light from a 200 μm optical fiber (NA = 0.5) diverged substantially because of its cone-shaped emission profile. Projector-based illumination stayed collimated because of relay optics made of tube and scan lenses. The two right panels show photon propagation within cortical tissue (anisotropy factor g = 0.9), where photons scatter and attenuate in brain tissue for both illumination methods. Compared with optical fiber delivery, projector-based illumination preserved higher photon density at greater cortical depths. The color scale shows log10-transformed irradiance (mW/mm²). Black lines mark where light reached 0.1 mW/mm², a typical threshold for activating stGtACR2^28^. **b)** Responses of three example single units in the supragranular (top), granular (middle) and infragranular (bottom) layers of V1. For each unit, the raster plot shows spike times on individual trials for two conditions: visual stimulation only (black) and optogenetics only (blue). Below the raster plot, PSTHs show the trial-averaged firing rate for the visual stimulation condition (upper, gray) and the optogenetics only condition (lower, blue). The blue shading marks light delivery (0–200 ms; 473 nm). **c)** Change in spike rate during the stimulus window (0–200 ms) relative to the pre-stimulus baseline, plotted against cortical depth, for visual stimulation (black) and optogenetics (blue). Values range from −100 (complete silencing) to +100. Each dot is one neuron, plotted at its recording depth below the cortical surface. Lines and error bars show the mean ± SEM in 100 µm depth bins. The dashed line marks no change. Shaded bands mark the supragranular (0–350 µm, pink), granular (350–450 µm, green) and infragranular (450–1000 µm, olive) layers. Stars mark the example units shown in (b). **d)** Effects of patterned optogenetic inhibition on behavioral performance. Hit rates were measured during a left–right Gabor visual discrimination task under different optogenetic illumination patterns targeting the left posterior cortex. Pink bars are trials with the Gabor in the left visual field (ipsilateral), and purple bars are trials with the Gabor in the right visual field (contralateral). Three illumination patterns were tested: the entire posterior cortical region, including V1 and surrounding areas (Posterior cortex); V1 alone (Full V1); and the surrounding cortical regions excluding V1 (Outside V1). The middle images show each illumination pattern projected onto the cortical surface. The image on the right shows the whole brain, with the red box marking the posterior region seen in the pattern images. Bars show mean ± SEM hit rate across sessions from one pilot mouse (8 sessions in total). Hit rates were compared within each side by one-way ANOVA followed by Tukey’s HSD test; **p < 0.01; n.s., not significant (one-way ANOVA). Full statistics are given in Supplementary Table 5.

We next sought to validate this prediction *in vivo*. We performed two experiments, addressing the ability of the system to modulate, respectively, neuronal activity and behavior. First, we conducted extracellular recordings with Neuropixels probes across cortical depths during blue-light illumination (200 ms, 473 nm) in mice expressing stGtACR2 (AAV1-CaMKIIα-stGtACR2-FusionRed) in V1 (Supplementary Fig. 6). The simulations indicate that fiber-coupled and projector-based illumination produce comparable irradiance profiles within the tissue (Fig. 5a), so either source can be used to assess the effect of inhibition across cortical layers. We used fiber-coupled laser illumination, calibrated to the same power density at the cortical surface (1.62 mW/mm²; see Methods), because combining Neuropixels recordings with projector-based stimulation, although possible in principle, is technically very challenging, as it requires probe insertion at a steep oblique angle to avoid the large objective lens above the animal (Supplementary Fig. 7).

Representative raster plots and peri-stimulus time histograms (PSTHs) showed near-complete suppression of spiking during the 200 ms illumination period at supragranular (L1–L2/3), granular (L4) and infragranular (L5–L6) depths (Fig. 5b, blue). Within the same session we also presented a Gabor patch for 200 ms (see Methods), and visual stimulation elicited clear responses starting from approximately 50 ms after onset (Fig. 5b, gray), in line with previously reported latencies in mouse V1^29,30^. Quantifying firing-rate changes across depths, by comparing spike counts during the 200 ms illumination period with the preceding 200 ms of baseline, confirmed substantial reductions across all three layers (Fig. 5c). Sensory-evoked responses were also suppressed when optogenetic illumination was applied simultaneously with visual stimuli (Supplementary Fig. 8). Significant inactivation could be observed down to approximately 800 µm below the cortical surface (Fig. 5c), and then subsided below this depth, which was deeper than the approximately 600 µm predicted by the Monte Carlo simulations, most likely because the effect of photoinhibition propagates through intracortical connections, so that suppression is not confined to the volume directly reached by the light^31^.

We next asked whether different spatial patterns of illumination produced measurable behavioral effects, using mice trained on a left–right visual discrimination task (Fig. 5d; see Methods). Three patterns were tested over the left posterior cortex: the entire posterior region including V1 and surrounding areas (Whole posterior), V1 alone (full V1), or the regions surrounding V1, but excluding V1 itself (outside V1). As a control for spurious effects of illumination, we verified that, for Gabor patches shown in the left visual field (ipsilateral to the illuminated hemisphere), hit rates remained above 70% across all conditions (1 animal, 8 sessions). For patches shown in the right visual field (contralateral to optogenetic inactivation), full posterior illumination reduced the hit rate to approximately 40%. Illumination restricted to V1 did not change hit rates compared to values observed without illumination, whereas illumination of the surrounding regions – including higher-order visual areas^32^ but excluding V1 – reduced it to approximately 30%, similar to full posterior illumination. The behavioral effect therefore depended on the spatial distribution of illumination, something that cannot typically be controlled when using fiber-based illumination. Overall, these results demonstrate that projector-based patterned illumination is effective in modulating both neural activity and behavior and highlight its potential for investigating the contributions of distinct cortical regions to perceptual decision making and other cognitive functions.

### Increasing illumination diameter recruits widespread cortical activity in V1 but not in PFC

To investigate how the size and location of optogenetic illumination influence cortical activity, we applied circular illumination spots of 50 to 500 μm diameter to the PFC or to V1 in a cohort of mice distinct from that used in the inhibition experiments described above. Mice expressed the red-shifted excitatory opsin ChrimsonR (AAV9-CaMKIIα-ChrimsonR-mScarlet-Kv2.1)^33^ together with GCaMP6f in layer 2/3 neurons (Rasgrf2-2A-dCre × Ai148D with trimethoprim induction)^34–36^ (Supplementary Fig. 6), and cortical activity was monitored with widefield calcium imaging (Fig. 6a). ΔF/F signals were z-scored, and pixels exceeding z > 1.96 (2 standard deviations) relative to baseline were used to visualize the spatial distribution of evoked responses (See Methods). To control for false positives arising from testing many pixels, we further applied a Benjamini–Hochberg false discovery rate (FDR) correction (q < 0.05) (Supplementary Fig. 9). At smaller spot diameters (50–200 μm), responses were weak and remained spatially restricted near the illumination site in both regions. Instead, as the spot diameter increased the spatial distribution diverged between V1 and PFC (Fig. 6a, Supplementary Fig. 10-11). In PFC responses remained predominantly localized even at illumination diameters of 400–500 μm, whereas V1 illumination at such large diameters produced widespread responses extending beyond the illuminated region and into higher-order visual areas (HVAs). This pattern could be reliably observed across animals (n = 4 mice; Fig. 6a; Supplementary Fig. 11). As a control for optical artifacts, we applied the same illumination patterns to the primary somatosensory cortex (S1) in the same mice, a region that received no viral injection and therefore did not express the opsin. No illumination-evoked responses were detected following S1 illumination (Supplementary Fig. 12).

**Figure 6.**
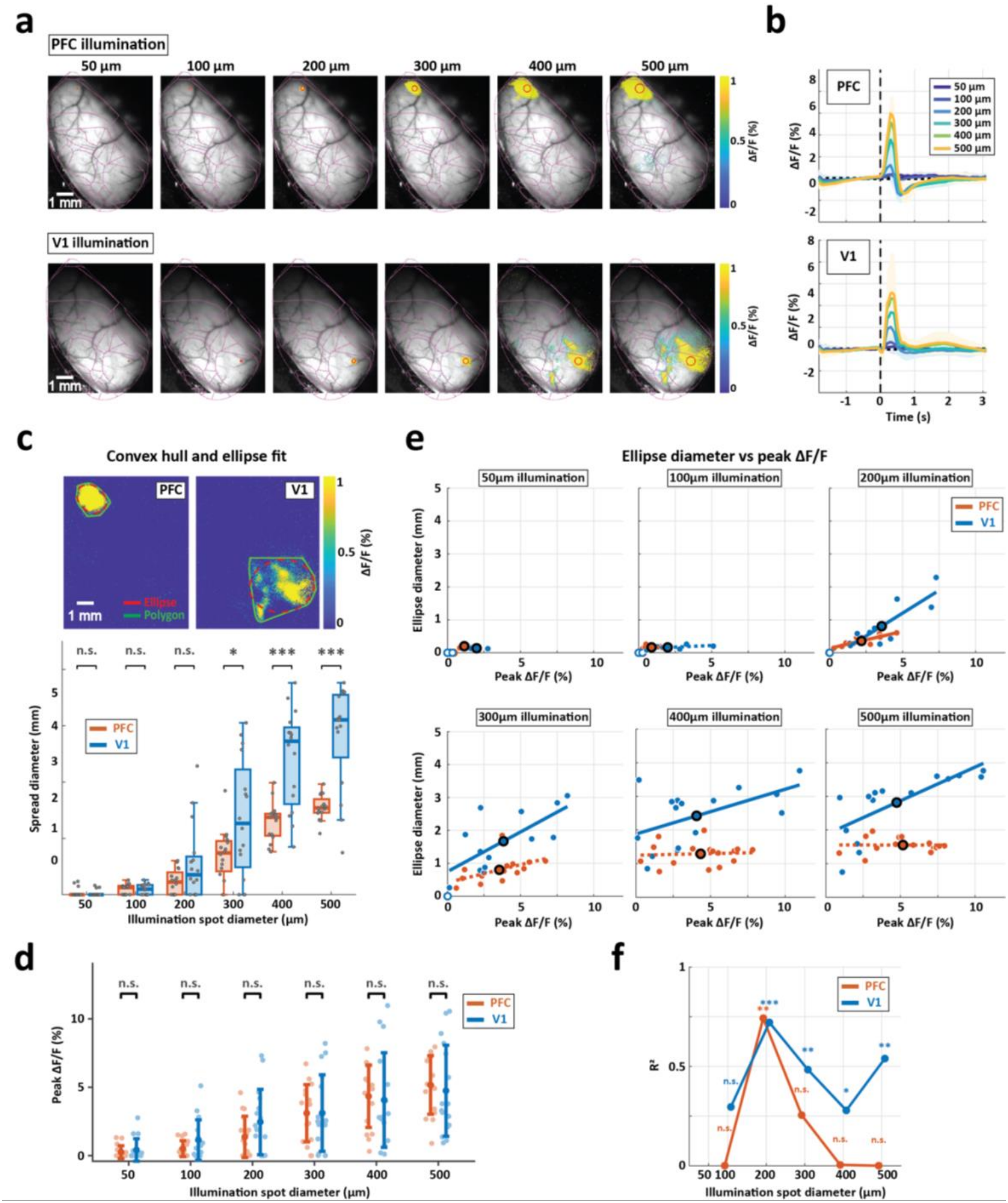
Spatial extent of optogenetically evoked activation in PFC and V1 across illumination spot sizes. **a)** Spatial distribution of cortical calcium responses following optogenetic illumination of PFC (top) and V1 (bottom), using illumination spot diameters ranging from 50 to 500 µm. Pixels exceeding a threshold of z > 1.96 relative to baseline are displayed using a color scale representing ΔF/F (%). Red circles indicate the locations and diameters of illumination spots. Magenta outlines indicate cortical region boundaries derived from the Allen Mouse Brain Atlas and overlaid on the anatomical images. Scale bars, 1 mm. **b)** Time courses of calcium responses measured within the illuminated regions for each illumination spot diameter during PFC (top) and V1 (bottom) illumination (4 animals, 16 sessions each for PFC and V1). Lines show the mean and shaded areas the SD across sessions. Dark purple, purple, blue, turquoise, green and orange lines represent illumination spot diameters of 50, 100, 200, 300, 400 and 500 µm, respectively. Dashed vertical lines indicate optogenetics onset (0 s). **c)** Quantification of the spatial spread of evoked calcium responses in PFC (orange) and V1 (blue) across illumination spot diameters (bottom). The spatial extent of evoked responses was estimated by applying a convex hull algorithm to FDR-corrected suprathreshold pixels, followed by ellipse fitting, shown for V1 (upper right) and PFC (upper left). Green outlines indicate convex hull polygons, and red dashed outlines indicate fitted ellipses. Spread diameter is the mean of the major- and minor-axis lengths of the fitted ellipse. Sessions without suprathreshold pixels inside the illumination spot were assigned a spread diameter of 0. Box plots show the median and interquartile range, with whiskers extending to 1.5× the interquartile range, and individual sessions represented by gray dots (4 animals, 16 sessions each for PFC and V1). PFC and V1 were compared at each diameter with a two-sided Welch’s t-test, Holm–Bonferroni corrected across diameters. Scale bar, 1 mm. **d)** FDR-corrected peak ΔF/F of the time courses shown in *b*, measured per session, during PFC (orange) and V1 (blue) illumination at illumination spot diameters of 50 to 500 µm. Dots show individual sessions, and large circles with error bars show the mean ± SD. PFC and V1 were compared at each diameter with a two-sided Welch’s t-test, with each diameter tested independently. **e)** Ellipse diameter (from *c*) against peak ΔF/F (from *d*) during PFC (orange) and V1 (blue) illumination at illumination spot diameters of 50 to 500 µm. Filled dots show sessions with a response (ellipse diameter > 0), which were included in the regression; open circles show sessions without a response, which were excluded from the regression fitting. Large circles show the mean of the included sessions. Lines show least-squares linear regressions (solid, slope significantly different from zero; dotted, not significant), computed only when at least 8 sessions per area responded (responding sessions, PFC/V1: 50 µm, 3/3; 100 µm, 9/9; 200 µm, 10/11; 300 µm, 14/13; 400 and 500 µm, 16/16). **f)** Variance in ellipse diameter explained by peak ΔF/F (R²) for the regressions in (e). Slopes were tested against zero with a two-sided t-test (df = n − 2; equivalent to testing R² > 0), with each diameter tested independently. No value is shown at 50 µm (too few responding sessions). n.s., not significant; *P < 0.05; **P < 0.01; ***P < 0.001.

We next characterized the temporal profiles of calcium responses at the illumination sites, averaged over the entire illuminated area (Fig. 6b, Supplementary Fig. 13). Both regions exhibited transient increases in fluorescence, with larger spot diameters producing larger amplitudes (Fig. 6b). In PFC, spots of 300 µm or larger were followed by a pronounced undershoot below baseline that recovered over the following seconds, whereas V1 responses returned to baseline with little to no undershoot. This undershoot was present in PFC in all four animals, whereas V1 only showed an undershoot in one of them (Supplementary Fig. 13). Laminar electrophysiological recordings confirmed that the illumination drove clear single-unit responses, with a substantial fraction of units excited across cortical depths. However, a comparable fraction was inhibited rather than excited (Supplementary Fig. 14), consistent with previous reports that driving excitatory neurons optogenetically suppresses a considerable portion of the local population^33,37^. To quantify the difference in the spatial extent of optogenetically-evoked activity, we delineated the outer boundary of evoked calcium responses with a convex hull algorithm and fitted an ellipse to the resulting polygon, using its diameter as a measure of spatial spread (Fig. 6c, top; see Methods). This diameter increased with illumination spot diameter in both regions (4 animals, 16 sessions, 18 conditions, 6480 trials; Fig. 6c, bottom), but the extent of the increase differed: no significant differences were observed between V1 and PFC for diameters ranging between 50 and 200 μm (p = 0.63, 0.97, and 0.069, respectively), whereas at 300, 400, and 500 μm V1 illumination produced significantly larger spread diameters than PFC (p = 0.029, 3.9 × 10⁻⁵, and 7.1 × 10⁻⁶, respectively; Fig. 6c).

We next asked whether the greater spatial spread in V1 was simply a consequence of stronger local activation.

We first compared the peak ΔF/F within the illuminated area between the two regions (Fig. 6d). Peak amplitude increased with spot diameter in both areas and did not differ between PFC and V1 at any diameter (p = 0.5, 0.131, 0.136, 0.991, 0.793, and 0.674 respectively), so the two regions were driven to comparable local response amplitudes. Peak amplitudes nevertheless varied considerably across sessions, so we also asked whether sessions with larger peak responses showed larger spread, plotting ellipse diameter against peak ΔF/F for each illumination diameter and fitting a linear regression in each region (Fig. 6e,f). For a diameter of 50 µm too few sessions responded to allow a fit (3 of 16 in each region), and at 100 µm the slope did not differ from zero in either region. In V1, spread increased as a function of peak amplitude for illumination diameters of 200, 300, 400 and 500 µm (slope = 277, 241, 133 and 201 µm per 1% ΔF/F, R² = 0.72, 0.48, 0.28 and 0.54, p < 0.001, p = 0.008, p = 0.036 and p = 0.001). In PFC, spread increased with amplitude only for a 200 µm illumination diameter (slope = 103 µm per 1% ΔF/F, R² = 0.74, p = 0.001), showed a non-significant trend at 300 µm (slope = 108 µm per 1% ΔF/F, R² = 0.25, p = 0.066), and was independent of peak amplitude at 400 and 500 µm (slope = 9 and −1 µm per 1% ΔF/F, both p > 0.8). The greater spread in V1 therefore cannot be attributed to stronger local activation. Instead, the dependence of spread on local amplitude is itself region-dependent, with V1 responses continuing to expand with increasing drive at every diameter above 100 µm while PFC responses did so only at 200 µm.

Together, these findings show that the spatial extent of the evoked response is determined not only by the illuminated area or by the evoked response amplitude, but also by the cortical region targeted. At matched illumination diameters, and with comparable local peak amplitudes in the two regions, V1 responses spread substantially further than PFC responses. The two regions also differed in how spread depended on peak amplitude, with V1 spread increasing as the local response grew stronger while PFC spread became independent of it at the largest diameters. The spatial extent of evoked activity therefore cannot be inferred from the illuminated area alone. Widespread recruitment following V1 stimulation is consistent with the organization of cortico-cortical projections^32,38^, and which areas are recruited is known to depend on the site stimulated^14^. However, how the recruited area grows with the illuminated area, and how that differs between cortical regions, has, to our knowledge, not been characterized systematically. Measuring it requires imaging and stimulating at the same time, which this platform enables.

## Discussion

In this study, we developed an integrated experimental platform combining widefield calcium imaging, projector-based patterned optogenetics, and behavioral monitoring to investigate the functional organization of cortical networks and their causal contributions to behavior. By incorporating a commercially available laser-scanning projector into a widefield imaging system, we established a flexible approach for delivering spatially patterned optogenetic illumination across large cortical areas. The platform allows stimulus-responsive cortical regions to be identified through calcium imaging and subsequently targeted using illumination patterns that reproduce their spatial geometry across experimental sessions. We characterized the spatial and temporal properties of projector-based illumination and validated optogenetic inhibition through computational modeling, electrophysiological recordings, and pilot behavioral experiments. The behavioral effect depended on which cortical region was illuminated: illumination restricted to V1 left performance close to control levels, while illumination of the surrounding posterior cortex impaired it, a distinction that is difficult to make with fiber-based delivery. Combining patterned optogenetic excitation with simultaneous widefield calcium imaging further showed that the spatial extent of evoked cortical activity depends not only on illumination diameter but also on the targeted cortical region. V1 illumination produced widespread calcium responses extending into HVAs at larger illumination diameters, whereas PFC illumination generated predominantly localized responses, despite comparable local peak fluorescence amplitudes. These findings highlight the importance of considering both optical stimulation parameters and regional network properties when interpreting the spatial effects of cortical optogenetic perturbations.

Understanding the causal contributions of cortical regions to sensory processing and perceptual decision-making requires experimental approaches that can manipulate neuronal activity while monitoring the resulting changes across distributed cortical networks. Several systems combine photostimulation with mesoscale imaging, but they differ in where and how the illumination spot is formed, i.e. either at the light source or in the optical path. Digital micromirror devices switch individual mirrors to form arbitrary two-dimensional patterns and have been used for combined stimulation and imaging at the millimeter scale^14,19,21,39^. Galvanometer-based scanning instead steers a beam of fixed shape to one or more discrete points, delivering light to individual sites rather than forming a spatial pattern^6,7,9,12,13^. Two-photon holographic stimulation can address targets in three dimensions, but the stimulation area it can cover remains small, with sub-millimeter fields of view^40^, although raster-scanned two-photon photostimulation on a mesoscope has recently extended two-photon targeting to a 5 mm field^41^. The nearest equivalent to the present system is the digital micromirror platform^14,19^, which likewise combines mesoscale imaging with patterned stimulation across the dorsal cortex.

What distinguishes the present approach is its versatility and accessibility, something that is underscored by two key innovations. First, the MEMS laser projector integrates pattern generation, RGB laser sources and focus-free projection into a single consumer device driven like an ordinary display. Thus, the stimulation pathway requires no separate light source, no spatial modulator and no dedicated pattern-control hardware. With up to 4.1 mW/mm² at the cortical surface, the projector both drove and suppressed cortical activity, so the light available from a consumer device is not what limits this class of experiment. Illumination pattern and color are both defined in software and, because the pattern is written by scanning a single beam, the irradiance delivered to each point is set by per-pixel modulation and can thus be uniform across the projected field. In contrast, in DMD-based systems the illumination pattern inherits the typically Gaussian profile of the beam illuminating the array, so uniform irradiance requires additional homogenizing optics such as use of multimode fiber^14^. In our system, integrating patterned optogenetics into a widefield imaging setup requires nothing beyond a consumer projector and a reconfiguration of the excitation path with catalogue optics, at a substantially lower cost than a dedicated photostimulation module. The second innovative aspect is the registration procedure that we developed. This procedure transforms masks from imaging into projector coordinates using vascular landmarks and projector–camera calibration. This allows to carry over illumination patterns across experimental sessions, thus reducing the time that has to be devoted to preparatory activities compared to actual experiments.

Importantly, shaping the illumination to a functionally defined region requires the shape to be preserved at the cortical surface. Previous studies have characterized how light scattering and absorption influence illumination within the brain^25,26,31^. Consistent with these reports, our measurements revealed that, although low-intensity light extended beyond the intended illumination boundary, the high-intensity portion remained spatially confined, with comparable full widths at half maximum between white paper and cortical tissue. The projector-based system therefore preserves the principal spatial geometry of illumination patterns at the cortical surface, in line with the results obtained via Monte Carlo simulations, despite the expected peripheral light scattering. The spatial extent of the physiological effect of illumination can, however, spread substantially further than the photostimulation light, because of strong coupling between cortical neurons^31^. Our recordings are consistent with this for what pertains to the laminar spread of inactivation, in that suppression persisted to approximately 800 µm in depth, beyond the approximately 600 µm predicted by the Monte Carlo simulations. The surface spread of optogenetic inactivation beyond the illuminated pattern must also be taken into account. In fact, a previous study questioned the necessity of precisely confining illumination patterns, given that the effect extended approximately 0.8 mm beyond the directly illuminated cortical surface, depending on light intensity and the opsin used^31^. However, in our preliminary experiment in one animal (8 sessions), illumination restricted to left V1 produced performance close to the level without illumination, whereas illumination of the surrounding posterior cortex excluding V1 impaired performance as strongly as illumination of the whole posterior region. This result highlights the importance of confining illumination to functionally-defined cortical areas. In fact, the spatial extent of the illumination patterns appeared to be directly related to the observed behavioral effect, something that fiber-based illumination would not have been able to precisely investigate. Reports that secondary visual regions contribute causally to visual behavior^42^, and that V1 is not invariably necessary for task performance while its inactivation can nonetheless substantially impair it^4,10^, are in line with the effects we observed and represent a preliminary validation of the importance of confining the spread of illumination in optogenetic experiments.

Furthermore, our experiments revealed pronounced differences in cortical recruitment following V1 and PFC illumination. At smaller illumination diameters of 50–200 µm, calcium responses remained locally restricted in both regions. At larger diameters of 300, 400 and 500 µm, instead, V1 illumination produced significantly greater spatial spread, with activity extending into HVAs, whereas PFC responses remained confined to the illumination site. Local peak ΔF/F did not differ significantly between V1 and PFC at any diameter, so the differences in spatial spread cannot be explained by differences in evoked amplitudes between the two regions. These findings are consistent with previous studies demonstrating that optogenetic stimulation of neuronal ensembles in mouse V1 can modulate calcium responses in other visual cortical areas^40^. Similarly, optogenetic stimulation of rat V1 has been shown to recruit activity in V2 using functional ultrasound imaging and electrophysiology^43^. In macaques, optogenetic excitation of V1 has also been associated with increased activity in multiple visual association areas, including V2/V3, V4, and MT^44^. The anatomical organization of visual cortical networks offers a possible explanation for these observations. Previous studies have demonstrated that cortical activity patterns are associated with the organization of long-range axonal projections^38^, while functionally organized feedforward and feedback connections link V1 with surrounding HVAs^32,45,46^. As illumination diameter increases, a larger population of V1 neurons is activated, including neurons projecting to different HVAs, which could facilitate the recruitment of additional visual cortical regions. The organization of prefrontal connectivity may account for the contrasting result in PFC. In fact, while V1 projects densely to immediately adjacent higher visual areas, prefrontal areas send their long-range projections largely to subcortical structures and to cortical targets outside the dorsal surface accessible to widefield imaging^47,48^. Prefrontal activation would therefore be expected to preferentially engage targets that are not contiguous with the illumination site, rather than to spread into neighboring cortex, so that less of the evoked activity would be returned to the surrounding cortex through recurrent connections. The two cases may also differ in the type of connection involved, with feedforward projections from V1 to higher visual areas acting as drivers and prefrontal projections to surrounding areas acting more as modulators, which would be less likely to evoke activity on their own^49^.

These observations also relate to a recent report combining patterned optogenetic stimulation with widefield imaging across the dorsal cortex^14^. There, the extent of recruitment depended on the position of the stimulated region within a network. Spontaneous cortical activity falls into repeating patterns that resemble sensory-evoked responses, and spreads from modality-specific sources toward common sinks^38^. Stimulating a region where such a pattern typically begins evoked widespread responses, whereas stimulating a region engaged later in the same pattern produced predominantly localized ones. Our results confirm that the extent of recruitment depends on which region is stimulated, but also address a different – yet complementary – question: how the extent of optogenetically-evoked responses vary as a function of the size of illuminated area, and therefore as a function of the number of neurons being activated. Our results show that the effects of activating V1 and PFC were indistinguishable for illumination diameters up to 200 µm but diverged above this value. Thus, using a single spot size can mask or reveal inter-areal differences depending on which size is chosen, as the spatial extent of evoked cortical activity is determined by the combination of illumination diameter, local response amplitude, and the neuronal populations and cortical networks engaged by optogenetic stimulation.

The time course of the evoked responses points towards the same direction. At the larger illumination diameters, evoked responses in PFC were followed by an undershoot below baseline, which was weaker or absent in V1. Suppression after strong cortical drive has been described before at the level of single neurons, where a substantial fraction of units is suppressed rather than driven^33,37^. Our laminar recordings show a similar mixture, with units excited, inhibited and unchanged at every cortical depth. Widefield and two-photon calcium recordings observed neural activity falling below the pre-stimulus baseline after intracortical microstimulation^50^. Our measurements show that the same effect follows patterned optogenetic stimulation, and that whether it is large enough to dominate the population signal depends on the region being stimulated. This matters for interpreting patterned manipulations, since the recorded signal does not simply return to baseline when the light goes off. Why the two regions differ is not resolved here. In particular, frontal and association areas differ from primary sensory areas in interneuron composition, containing relatively more somatostatin-expressing and fewer parvalbumin-expressing interneurons, with somatostatin interneurons recruited increasingly with the spatial extent of activation^51,52^. Inhibition may also be engaged directly, since the CaMKIIα promoter is not selective for glutamatergic cells when delivered by adeno-associated virus (AAV) and transduces a substantial fraction of cortical interneurons, in proportions that differ across regions^53^. Therefore, the engagement of inhibition might build up during stimulation and outlast it in PFC but not V1, although dedicated experiments would be required to study this in depth. Importantly, widefield calcium imaging does not directly identify the neuronal populations or pathways responsible for the observed calcium responses^16,54^, so the relative contributions of direct neuronal activation and network-mediated recruitment to the widespread V1 responses remain to be determined. Future studies combining patterned optogenetic stimulation with simultaneous electrophysiological recordings across cortical regions will be needed to better clarify the neuronal mechanisms underlying the observed spatial response patterns.

Together, our findings establish a novel, flexible approach for integrating functionally guided patterned optogenetics with widefield calcium imaging and behavioral monitoring, in which the shape of a measured cortical response defines the illumination pattern and can be re-applied across sessions. The behavioral experiments showed that the approach perturbs cortical activity strongly enough to change performance, and that the effect depends on which region is illuminated. The imaging experiments showed that the spatial extent of optogenetically evoked cortical activity depends on the targeted cortical region as well as on illumination geometry, and that varying the illuminated diameter is what makes such regional differences visible. Because the imaging field of view covers the whole dorsal cortex, a pattern can be placed in one area while activity is read out across the others, which is what causal studies of interactions between areas require. Spatially targeted cortical perturbations therefore represent a major step forward for the application of optogenetics in systems neuroscience, and the system presented here offers a simple, effective, and affordable way to implement this.

## Methods

### Animals

All procedures were approved by the Dutch Commission for Animal Experiments and the Animal Welfare Body of the University of Amsterdam (license AVD11100202215932). We used eight Rasgrf2-2A-dCre x Ai148D mice (C57BL/6J background; both sexes; 6-52 weeks old; Supplementary Table 4), group-housed on a reversed 12-h light/dark cycle with ad libitum food and water, except for the mouse trained on the behavioral task, which was water-restricted. GCaMP6f expression, predominantly in layer 2/3 neurons, was induced by an intraperitoneal injection of trimethoprim (TMP; 300 mg/kg), which stabilizes the destabilized Cre, at least two weeks before the first imaging session^34–36^.

### PDMS window fabrication

Polydimethylsiloxane (PDMS) cranial windows were made as described previously^22^. Silicone elastomer base and curing agent were mixed at 10:1, degassed under vacuum, poured into Petri dishes to a thickness of 300-400 μm, cured at room temperature for about 48 h and cut to cover the left hemisphere.

### Surgical implantation of PDMS cranial windows

PDMS windows were implanted as described previously^22^. Mice were anesthetized with isoflurane (4-5% induction, 1.5-2% maintenance) and received lidocaine 2% locally, carprofen (5–10 mg/kg, s.c.) for analgesia, dexamethasone (8 mg/kg, i.m.) before the craniotomy, and saline (10 ml/kg, s.c.) hourly. A head bar was fixed to the skull with adhesive and dental cement and a large craniotomy made over the left hemisphere. The skull over the left hemisphere was thinned with 0.9 and 0.5 mm drill bits and lifted off to expose the brain. The PDMS window was placed on the brain surface, aligned with the surrounding skull and fixed with adhesive and dental cement mixed with black ink to block stray light. A metal ring (1.8 cm diameter, 0.3 mm thick) with a removable cover protected the window between sessions. After surgery, mice were returned to their home cage and received antibiotics (Baytril, 25 mg/kg per day) and analgesia (carprofen, 10 mg/kg per day) for five days.

### Viral injection

Viral vectors were injected through the implanted PDMS window as described previously^22^, using glass capillaries pulled to a tip diameter of about 100 μm and mounted on a microinjector on a stereotaxic frame (Supplementary Table 2). A small incision was made in the PDMS with a 30-gauge needle and the capillary advanced until it touched the dura, which served as the depth reference. Injections were made at 250, 500 and 750 μm below the dura, 23 nL per depth, and the capillary was left in place for about 15 min before withdrawal. Both constructs were supplied at titers of 1×10¹³ vg/mL and diluted 1:1 with saline. For optogenetic excitation, AAV9-CaMKII-ChrimsonR-mScarlet-KV2.1 was injected into the prefrontal cortex (PFC) and V1. PFC injections were made at two sites relative to bregma (A/P +1.5 mm, M/L 1.0 mm; and A/P +0.5 mm, M/L 1.5 mm). V1 sites were identified functionally from the GCaMP response to Gabor patches, at approximately A/P -4.0 mm, M/L 2.0 mm, with exact coordinates varying between animals and a second injection at least 1 mm from the first. For optogenetic inhibition, AAV1-CaMKIIa-stGtACR2-FusionRed was injected into two V1 sites at least 1 mm apart, identified in the same way.

### Histology

Brains were fixed with 4% paraformaldehyde by perfusion, cryoprotected in 30% sucrose in saline, and cut into 50 µm coronal sections on a cryostat (Leica CM3050 S; chamber −29 °C, specimen −23 °C). Sections were counterstained with DAPI and imaged to verify GCaMP6f and opsin expression (Supplementary Fig. 6).

### Dual-lick perceptual visual tasks

The mouse used for the behavioral experiments was originally trained on the center-of-mass (CM) task described previously^18^. In that task, two Gabor patches were presented simultaneously, one in each monocular hemifield, and the animal reported whether their spatial center of mass fell to the left or the right of the midline by licking the corresponding spout. The task required an estimate of the relative, rather than the absolute, position of the two patches, and was designed to test competing predictions about visuospatial perception. Training progressed in stages: a single large Gabor patch (∼30°) presented unilaterally, then smaller patches (∼15°) at six unilateral locations spanning the monocular field, and finally bilateral configurations of increasing difficulty, with the stimulus duration reduced to 200 ms at the last stage. The criterion was >70% hit rate overall and >60% in each condition (see Takahashi et al., 2025^18^ for the full training sequence, stimulus locations and trial structure). The animal reached criterion for the unilateral configurations but not for the bilateral ones, and therefore did not acquire the full CM task. For the present study we consequently tested it only on the unilateral stage, a left–right discrimination of a single Gabor patch, which it performed reliably. This simpler task was sufficient to validate the patterned optogenetic system, because it already required the animal to localize a stimulus in the hemifield contralateral to the illuminated hemisphere, and so yielded an interpretable change in hit rate upon V1 inactivation. Milk was delivered through two lick spouts placed in front of the mouth and positioned with adjustable micromanipulators under camera guidance (Fig. 2c). Each spout was coupled to a piezoelectric sensor, so that tongue contact generated a voltage transient detected by an Arduino-based lick-detection system, which also opened the solenoid valves delivering the reward (Fig. 2c.16-25, Fig. 2e). An infrared camera and illuminator (Fig. 2c.26,27) recorded pupil dynamics and facial movements without introducing visible light. On experimental days, a Gabor patch (10° in diameter, 0.04 cycles per degree, 100% contrast, vertical orientation) was presented for 200 ms in either the left or the right visual field. Mice reported the side of the stimulus by licking the corresponding spout, and correct responses were rewarded with milk.

### Patterned optogenetic illumination

The optical pathway, the hardware and software architecture and the registration pipeline are described in depth in the Results (Figs. 1c, 2 and 3). The complete optical layout, including the position of every component and the distances between them, is given in Supplementary Figs. 1 and 2, and the manufacturer, model and specifications of all optical components, additional hardware, software and reagents are listed in Supplementary Tables 1–4; custom control, acquisition and analysis code is available in the online repository (see Data and code availability). The Methods therefore describe only the settings and procedures not covered by these sources. Patterned illumination was generated with a MEMS-based laser-scanning projector (Fig. 2b, Supplementary Table 1), which combines five laser diodes (445-639 nm) onto a scanning MEMS mirror and sets the intensity of each pixel during the scan. It was driven over HDMI by the Projector PC at 1,920 x 720 pixels and 60 Hz (16.7 ms per frame; Fig. 2e). This model has since been discontinued; other focus-free MEMS laser projectors should represent suitable alternatives.

### Image acquisition

#### Acquisition software and hardware

Widefield images were acquired with WidefieldImager^3,23^ on the Imaging PC, through the imaging pathway shown in Supplementary Figs. 1-2, using an sCMOS camera with 2,560 x 2,160 pixels of 6.5 x 6.5 μm. Pixels were binned 4 x 4 in most recordings (640 x 540 pixels, ∼21 μm per pixel at the cortical surface) and 2 x 2 in the remainder (∼10.5 μm per pixel). Gabor mapping and functional imaging (Fig. 6) were recorded at 20 Hz with alternating blue and violet excitation (10 Hz per channel), retinotopic mapping at 30 Hz with blue excitation only, and registration and illumination measurements (Figs. 3 and 4) at 30 or 60 Hz; exposure time was the inverse of the frame rate. A blue LED (470 nm) excited GCaMP6f and a violet LED (405 nm) provided a reference signal for hemodynamic correction, each delivering 1–5 mW at the cortical surface. Each camera exposure triggered an Arduino running the LEDswitcher firmware (WidefieldImager repository), which lit a single LED for that frame, alternating between blue and violet on successive frames. Dichroic mirror 3 transmitted both the imaging excitation and the projector illumination to the cortex while reflecting green fluorescence (approximately 520-550 nm) towards the camera. It replaced the long-pass dichroic of the original widefield system^23^, which would have blocked the projector light. The complete optical layout, with all component models and the distances between them, is given in Supplementary Figs. 1-2 and Supplementary Table 1. The platform was controlled by three computers, each with its own Arduino (Fig. 2e, Supplementary Fig. 2): the Master PC ran the behavioral task and the visual stimuli, the Projector PC drove the projector, and the Imaging PC ran the widefield acquisition, with the Arduinos distributing trial, stimulus and illumination triggers between them over coaxial cables (BNC connectors) or regular wires. In each trial, the Master PC’s Arduino sent trial-start, stimulus-onset and trial-end signals to a National Instruments I/O device on the Imaging PC, which WidefieldImager used to start recording, mark stimulus onset and stop recording. It also set the illumination mode (blue, violet or alternating) and recorded four analog channels at 1 kHz with a timestamp per sample: the stimulus trigger, the blue and violet LED signals and the trial-start trigger.

#### Trial structure and data files

In each trial, imaging began 2 s before stimulus onset and continued for 3 s after it, followed by 5 frames with the LEDs off marking the end of the recording. Each trial was saved as a 16-bit TIFF stack, a MATLAB file of frame timestamps and trial structure, and a binary file of the analog recordings. WidefieldImager was used with minor modifications not affecting acquisition logic.

#### Visual stimulation for Gabor mapping

Gabor patches (10° diameter, 0.04 cycles per degree, 100% contrast, vertical orientation) were presented on a gray background with GNU Octave and Psychtoolbox-3^55^ on the Master PC, centered at 35°, 65° or 95° azimuth in the right visual field with the lower edge at eye height (Supplementary Fig. 3). Stimuli were shown on two 15.6-inch monitors (1,920 × 1,080 pixels; 60 Hz), placed in a V-shaped configuration in front of the mouse, each at 45° to the body axis, with the closest point of the right monitor 11 cm from the right eye (Figs. 1a and 2a) – and correspondingly for the left monitor. Each trial consisted of 3 s of gray screen, 2 s of stimulus and 3 s of gray screen, followed by a 5 s pause, with 30 trials for each patch position. Trigger signals were generated by an Arduino (custom firmware) on commands from the Master PC.

#### Visual stimulation for retinotopic mapping

Retinotopic mapping stimuli were generated on the Master PC in Python with PsychoPy^56^ and WarpedVisualStim^57^, shown on the right monitor and spherically warped so that angular size and speed of the stimulus were constant across the screen, independent of eccentricity^58^. A 20°-wide bar drifted at 10° s⁻¹ across a gray background in four directions, acting as a moving aperture onto a checkerboard of 25° squares reversing contrast at 6 Hz, so that only the part of each square falling inside the bar was visible (with a presentation lasting about 13.7 s per horizontal and 10.8 s per vertical sweep). Each trial consisted of 3 s of gray screen, one sweep, 3 s of gray screen and a 5 s pause, with directions randomized within each repeat and 20 repeats per direction; one imaging trial was recorded per sweep and assigned to its direction from the stimulus log. For analyses, trials were averaged per sweep direction and the response phase of each pixel was obtained via Fourier transform (code adapted from Zhuang et al., 2017^57^). Phase maps of opposite directions were subtracted from each other to give altitude and azimuth maps, cancelling the hemodynamic delay, from which a visual field sign map was computed (Gaussian smoothing, σ = 5 pixels) to delineate V1 and higher visual areas.

### Analysis of imaging data

#### Data import and synchronization

All analyses used Python software (v3.11; Supplementary Table 3) with our custom-made graphical user interface (Calcium-Imaging-GUI, Supplementary Fig. 4; see Data and code availability), and analog files were read with wfield^23^. Because the camera and the NI device had separate clocks, the last illuminated frame of each trial was matched to the last LED pulse in the analog recording. The frame closest to the stimulus-onset signal defined stimulus onset and earlier frames the baseline; trials without a baseline were excluded. Retinotopic mapping sessions were recorded with the blue LED alone. Without violet reference frames, these data were analyzed without hemodynamic correction.

#### Channel separation, frame quality control, ΔF/F and hemodynamic correction

Data were analyzed with custom Python code within Calcium-Imaging-GUI. Frames were assigned to the blue or violet channel from their mean intensity, which was consistently higher under blue than under violet illumination. For each trial, the mean intensity of each frame was z-scored across the trial. This separated frames into three levels: highest for blue frames, intermediate for violet frames and lowest for frames with both LEDs off. Frames were assigned to each channel by thresholding on this value, and frames falling between the blue and violet levels were excluded as ambiguous. The exact thresholds are given in the analysis code (see Data and code availability). Dark frames within the last 10 frames marked the end of the recording, so the first of these and all later frames were discarded. Because the channels alternate, two consecutive frames of the same channel indicate a dropped frame, so both frames of such a pair were removed, as was any frame just before a dark frame. The remaining frames of each channel were linearly interpolated, pixel by pixel, onto the timestamps of all camera frames, and converted to ΔF/F = (F − F₀)/F₀, where F₀ is each pixel’s mean over the pre-stimulus frames of that trial. Hemodynamic correction was adapted from Couto et al. (2021)^23^: for each pixel, the violet ΔF/F was smoothed with a 5-frame moving average, and the blue ΔF/F was regressed on it by ordinary least squares with an intercept over the whole trial. This fitted signal was subtracted from the blue ΔF/F, and the result was re-baselined by subtracting its pre-stimulus mean.

#### Regions of interest and response time courses

Regions of interest were drawn manually in Calcium-Imaging-GUI. The trial-averaged ΔF/F movie was displayed with color-map limits set per recording (default 0–0.4% ΔF/F), paused at a frame with a clear Gabor-evoked response, and the activated area outlined and saved as a binary mask, which was overlaid on the vasculature image of the same session. Visual areas were outlined in the same way on the sign map. The numbered steps of this procedure, with the corresponding controls in the interface, are described in Supplementary Fig. 4.

#### Registration of functional maps to the projector field of view

Masks were transformed into projector coordinates with a custom Python script (Fig. 3). Functional maps recorded within a cropped region were first placed into the full-field image of the same session (Fig. 3b). Full-field vasculature images from the Gabor-mapping, retinotopic-mapping and experiment days were then aligned by 2D affine transformations estimated from three manually selected vascular landmarks per image pair (Fig. 3a, d), bringing all masks into the camera coordinates of the experiment day. That day’s reference image was acquired with the cortex illuminated by the entire projector field instead of the imaging LEDs, so that the projector’s coverage of the cortex was visible in the same image. The correspondence between camera and projector was calibrated on the same day (Fig. 3c): a grid of squares, generated with a custom Octave script on the Projector PC (Supplementary Fig. 5), was projected onto a flat white surface and imaged. The center of each square was located in the camera image and paired with its position in the projected grid, and a thin-plate spline transformation was fitted to these pairs, giving the projector position matching any point in the camera image. Because such a transformation can bend as well as shift, rotate and scale, it follows the distortion of the projected image. The registered outlines were filled into binary masks (1 inside the target region, 0 outside) and warped into projector space (Fig. 3e). Masks were made for the Gabor-responsive region, V1, V1 excluding the Gabor region, and the projector field excluding either the Gabor region or both V1 and the Gabor region, then transferred to the Projector PC (Fig. 2e, Supplementary Fig. 2) and projected onto the cortex (Fig. 3e,f).

#### Projection of optogenetic masks

Masks were projected by the Projector PC (Fig. 2e), running custom GNU Octave scripts with Psychtoolbox-3 and the instrument-control and image packages. The sequence of signals and events on a trial is shown in Supplementary Fig. 2. Before a session the masks for that animal were loaded as 1,280 × 720 pixel textures, together with all-black and all-white textures, and tinted by setting the blue channel to an intensity of 255. A sequence file from the Master PC specified which mask was shown on each trial. The Projector PC’s Arduino monitored two digital lines driven by the Master PC’s Arduino, pulsed at trial start and at stimulus onset, and sent a character over USB serial to the Octave script on each rising edge. The texture for the coming trial was drawn in advance, so that on the stimulus-onset character the script only had to flip the display. The pattern was switched on and off again 0.27 s later, a value set empirically so that illumination of the cortex coincided with the appearance of the Gabor patch, compensating for the fixed lag of the projection chain, and confirmed by imaging the projected light and the visual stimulus with the widefield camera (Fig. 4e). Onset and duration are both set in software, so the light can equally be started before the visual stimulus or held for longer. On each trial-start character the script compared its trial counter with the sequence index and, if they diverged, realigned and recorded the trial as missed. Flip times, the mask shown and any missed trials were saved.

#### Analysis of visually evoked responses

All calcium response maps were computed in MATLAB from the ΔF/F stacks produced by Calcium-Imaging-GUI (Supplementary Fig. 4). For each pixel, the mean ΔF/F over a 200 ms response window at stimulus onset was compared with the mean over the pre-stimulus baseline. The difference was divided by the standard deviation over that baseline, giving a z map. The true onset of illumination was determined by projecting green light onto white paper and recording the artifact with the widefield camera (Fig. 4e), and both windows were defined relative to this corrected onset, with the response window shifted one frame earlier. One-tailed p values were derived from the pixel z scores, one test per pixel, and maps were thresholded at z ≥ 1.96 or, after Benjamini-Hochberg correction, at a false discovery rate of q = 0.05 (Supplementary Fig. 9). Surviving pixels were overlaid on the contrast-stretched anatomical image of the same session, the rest left transparent. For the time courses (Fig. 6b, Supplementary Figs. 13), the ΔF/F was averaged over the pixels inside the illumination circle, then across sessions for each area and spot diameter.

#### Size of the optogenetically activated area

The spatial spread of the calcium response (Fig. 6c) was measured from the trial-averaged movies at stimulation diameters of 50-500 µm, using the activated pixels defined above. The cluster reaching the stimulation site was enclosed by a convex hull (MATLAB convhull), an ellipse matching its center and extent was computed from the second central moments, and the spread diameter was taken as the mean of its long and short axes. Recordings with no activated pixels at the stimulation site were given a diameter of zero rather than excluded. Diameters were averaged over runs, recordings and animals, and PFC and V1 compared at each diameter with a two-sided Welch t-test (Holm-Bonferroni corrected).

#### Electrophysiology

Extracellular recordings were made with Neuropixels 1.0 probes^59^ inserted through an opening in the PDMS window with a micromanipulator (Fig. 2d). Signals were acquired with the Open Ephys GUI^60^ at 30 kHz for the action-potential band and synchronized with imaging, stimulation and behavior by TTL pulses on the same system (Fig. 2e, Supplementary Fig. 2). The cortex was illuminated for 200 ms per trial with a fiber-coupled 473 nm blue laser (1.6 mW/mm² at the cortical surface) or a 637 nm red laser (4.1 mW/mm²), in both cases matched to the power density of the projector.

Recordings were processed with Neuroline^61^: data were preprocessed and spike-sorted with Kilosort4^62^ through SpikeInterface, and only units labeled good during curation were analyzed. Spike times were aligned to stimulus onset with a 6 ms correction for the hardware delay. Firing rates in a 200 ms baseline window and a 200 ms stimulus window were combined into a modulation index, (FRstim - FRbase) / (FRstim + FRbase) x 100, from -100 for complete silencing to +100; units without baseline spikes were excluded. Cortical depth was taken as (surface channel - unit channel) x 10 μm, with the surface channel set per recording, and units grouped into supragranular (0-350 μm), granular (350-450 μm) and infragranular (450-1,000 μm) layers. The index was averaged in 100 μm depth bins, excluding bins centered less than 200 μm below the surface.

#### Monte Carlo simulation of light propagation

Photon propagation was simulated with mcxyz.c (version 22 July 2019)^27^, a Monte Carlo solver written in ANSI C, with input generation and analysis in MATLAB. The simulated volume was a 4 × 4 × 4 mm cube of uniform cortical gray matter in 10 µm voxels, using the standard gray-matter optical properties of the package. Simulations were run at 470 nm, matching the blue illumination used for stGtACR2 (Fig. 5a; µ_a_ = 1.55 cm⁻¹, µ_s_ = 221 cm⁻¹), and at 635 nm, matching the red illumination used for ChrimsonR (Supplementary Fig. 14d; µ_a_ = 0.085 cm⁻¹, µ_s_ = 141 cm⁻¹), with an anisotropy factor g = 0.90 in both cases. Two 200 µm sources were compared: an optical fiber, with photons launched uniformly across the fiber face and directions sampled within the numerical-aperture cone (NA = 0.5, n = 1.36, half-angle 21.6°), and a collimated beam. Each was run with g = 0.90 and, for comparison, g = 1.00. Because the distributed version of mcxyz has no divergent-fiber launch mode, we added one; the patched source and the simulation scripts are in the online repository (see Data and code availability).

### Statistics

Analyses were performed in MATLAB (R2022b or R2026b), Python (v3.11) and R (Supplementary Table 3). Summary values in the text and figures are given as mean ± SEM unless stated otherwise, and box plots (Fig. 6c) show the median and interquartile range, with whiskers extending to 1.5× the interquartile range. Tests were two-sided and α was 0.05 unless stated otherwise. Pixel-wise comparisons of response maps (Fig. 6a, Supplementary Figs. 9–12) used one-tailed tests against the pre-stimulus baseline, with the false discovery rate controlled at q = 0.05 (Benjamini–Hochberg). PFC and V1 were compared at each illumination diameter with Welch t-tests, for spread diameter (Fig. 6c; Holm–Bonferroni corrected across diameters) and for peak ΔF/F (Fig. 6d; each diameter tested independently). Spread diameter against peak ΔF/F (Fig. 6e, f) was fitted by ordinary least squares, with slopes tested against zero (t-test, df = n − 2). Behavioral hit rates (Fig. 5d) were compared within each hemifield by one-way ANOVA followed by Tukey’s HSD test. Sample sizes are given in the figure legends. Significance is indicated as n.s. (not significant), *P < 0.05, **P < 0.01 and ***P < 0.001.

## Data and code availability

All image acquisition, image registration, projector calibration, projector control, visual stimulation and behavioral code is available at https://github.com/ktakahashi2023/Widefield-Patterned-Optogenetics. Example data supporting the findings of this study will be deposited in a public repository upon publication and are available from the corresponding author on reasonable request.

## Acknowledgments

This project was made possible through the support of a grant from the Templeton World Charity Foundation, Inc. (TWCF0646) to C.M.A.P, R.Y., and U.O., and a grant from the European Union (EIC Pathfinder project NAP, grant agreement 101099310) to U.O. The opinions expressed in this publication are those of the authors and do not necessarily reflect the views of Templeton World Charity Foundation, Inc. (https://www.templetonworldcharity.org/). The funders had no role in study design, data collection and analysis, decision to publish, or preparation of the manuscript. S.P.Q. and R.Y. also acknowledge support from the NINDS (RM1NS132981) and NEI (R01EY035248). We thank the members of the INTREPID consortium (https://arc-intrepid.com/) for discussions that shaped the experimental design and motivation of this work. We would also like to acknowledge administrative support by Dr. Reinder Dorman, IT support by Dr. Andreas Franzke, statistical advice by Dr. Francisco Páscoa dos Santos, and the technical contribution of the Technology Center of the University of Amsterdam.

## Author contributions

Conceptualization, KT, SPQ, RY, and UO.; Software, KT, SPQ, DB, TB, and YO.; Methodology, KT, SPQ, and DB.; Formal analysis, KT; Investigation, KT; Resources, KT, SPQ, JYW, GJH, CMAP, RY, and UO; Data Curation KT.; writing – original draft, KT.; writing – review and editing, KT, SPQ, DB, TB, CMAP, RY, and UO.; Visualization, KT; Supervision, RY and UO.; Funding acquisition, CMAP, RY, and UO.

## Declaration of interests

The authors declare no competing interests.

## Supplementary Information

**Supplementary Fig. 1.**
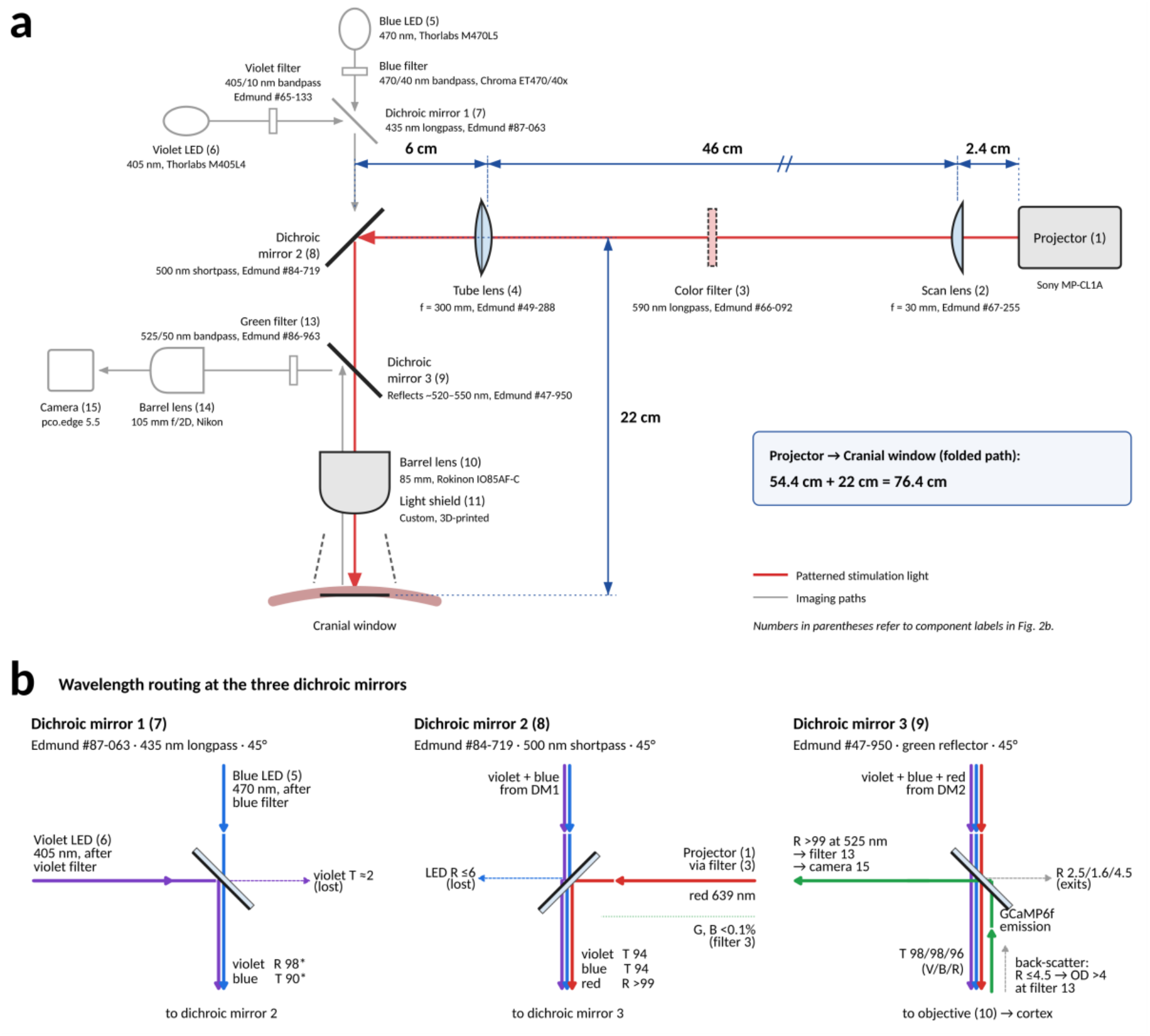
Optical layout and component spacing of the projection-based patterned optogenetic stimulation pathway. **a)** Schematic of the optical assembly shown in Fig. 2b, with the distances between components along the stimulation light path. Patterned light from the laser projector (1) was collimated by an aspheric scan lens (2) placed 2.4 cm from the projector. It then passed through a 590-nm longpass color filter (3; optional; used for red stimulation) and was relayed by an achromatic tube lens (4) placed 46 cm from the scan lens. After a further 6 cm, the stimulation light was reflected by dichroic mirror 2 (8; 500-nm shortpass) into the shared optical axis. It then travelled 22 cm downward through dichroic mirror 3 (9) and the objective barrel lens (10) to the cranial window. The total optical path from the projector to the cranial window was therefore 76.4 cm (54.4 cm horizontal + 22 cm vertical). These distances were chosen to align the focal plane of the projected image with the cortical surface and to scale the projected field to cover the visual cortex while maintaining sufficient irradiance. They can be adjusted for other experimental needs, for example to change the size of the projected field, to sharpen the stimulation pattern, or to increase the irradiance at the cortical surface. For GCaMP-based calcium imaging, blue (5) and violet (6) LED light passed through their respective bandpass filters and was combined by dichroic mirror 1 (7). Light then passed through dichroic mirror 2 into the shared optical axis. Fluorescence emitted from the cortex was reflected by dichroic mirror 3 through a green emission filter (13) and an imaging barrel lens (14) onto the widefield camera (15). A flexible 3D-printed light shield (11) mounted on the barrel lens blocked stray light. Red lines indicate the patterned stimulation light; gray lines indicate the imaging excitation and emission paths. Schematic not to scale. **b)** Details of the light paths at each dichroic mirror (7–9), drawn in the same orientation as in (a). Solid arrows are the main light paths and dashed arrows are minor fractions that leave the path. Numbers give transmission (T) or reflection (R) in percent. Dichroic mirror 1 reflects violet and transmits blue LED light onto one axis. Dichroic mirror 2 transmits the LED light and reflects the red projector light (639 nm) onto the same axis. Projector blue and green light are removed upstream by the color filter (3). Dichroic mirror 3 transmits violet, blue and red light to the cortex and reflects returning GCaMP6f fluorescence (R >99% at 525 nm) towards the camera. Back-scattered illumination it reflects (≤4.5%) is blocked by the emission filter (OD >4). Values for dichroic mirror 1 are modeled from specifications. Values for dichroic mirror 2 are for 0° incidence (R = 100 – T); at 45° its edge shifts slightly to shorter wavelengths, without limiting blue excitation. Values for dichroic mirror 3 are for 45° incidence, averaged over s- and p-polarization. Numbers in parentheses refer to component labels in Fig. 2b. Model and catalog numbers are shown in the figure; full specifications are in Supplementary Table 1. All transmission, reflection and optical density values were taken from manufacturer data. Values marked * are manufacturer specifications rather than values read from a manufacturer curve. OD, optical density.

**Supplementary Fig. 2.**
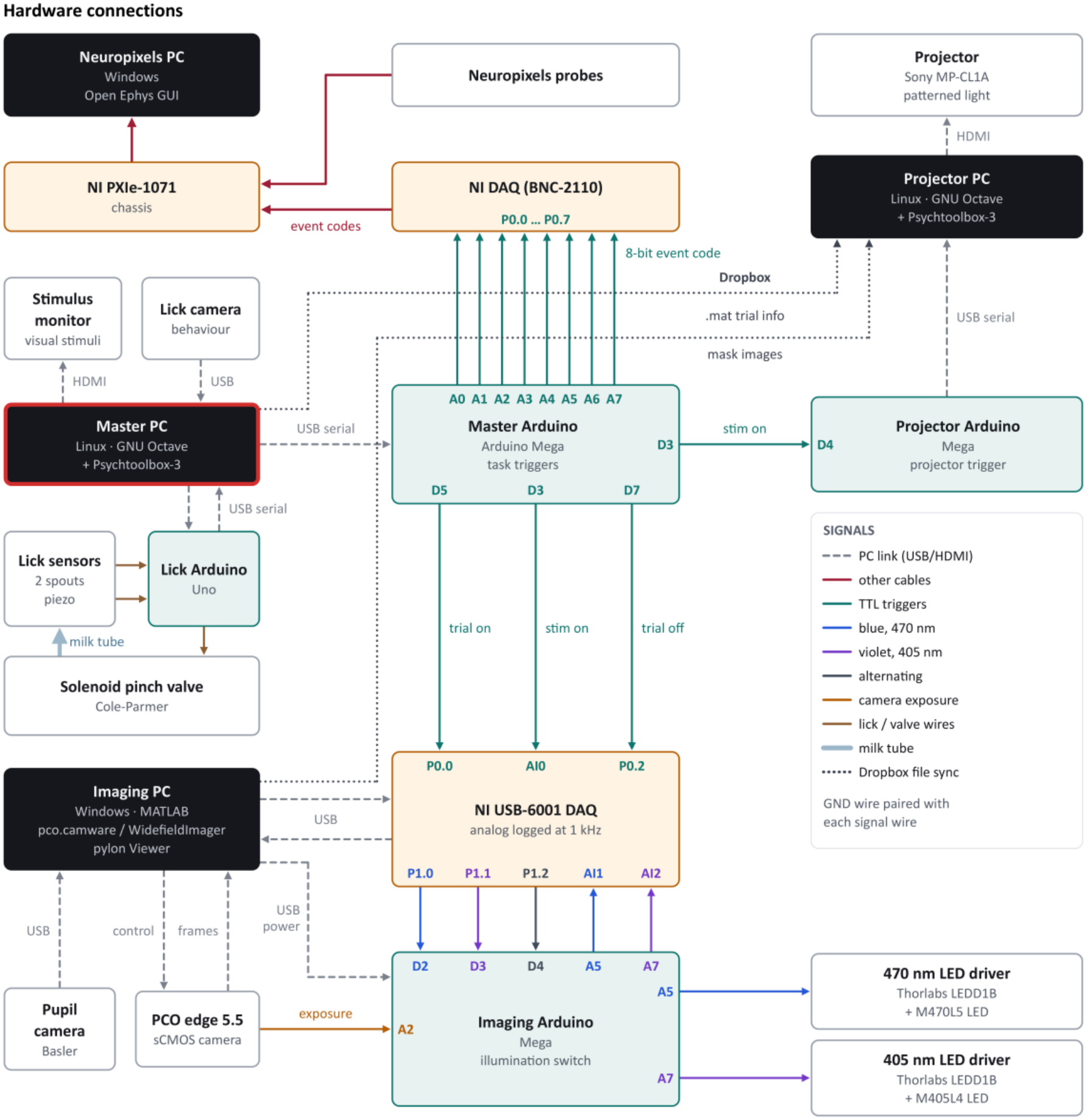
Diagram of hardware wiring connections among the behavioral, projector, widefield imaging and electrophysiology systems. Behavioral control: each session starts from the Master PC (red outline; Linux; GNU Octave with Psychtoolbox-3), which runs the task and shows visual stimuli on the stimulus monitor (via HDMI connection). Over USB serial communication, it sends event codes to the Master Arduino (Arduino Mega), which turns them into TTL pulses for trial onset (D5), stimulus onset (D3) and trial offset (D7). A Lick Arduino (Arduino Uno) reads two piezo lick sensors (left and right spouts), controls a solenoid pinch valve (Cole-Parmer) that delivers milk to the spouts and exchanges data with the Master PC over USB serial. A lick camera is connected to the Master PC over USB for monitoring the spouts. **Electrophysiology synchronization:** the Master Arduino writes an 8-bit trial code on pins A0–A7, wired one-to-one to digital lines P0.0–P0.7 of an NI BNC-2110 connector block. The connector block passes the codes to an NI PXIe-1071 chassis, which also receives the signals from the Neuropixels probes and is recorded by the Neuropixels PC (Windows; Open Ephys GUI). **Patterned photostimulation:** the trial conditions are generated by Octave on the Master PC as a .mat file and transferred to the Projector PC via Dropbox. Illumination masks generated on the Imaging PC also reach the Projector PC via Dropbox. The stimulus-onset TTL also goes to pin D4 of the Projector Arduino (Arduino Mega). The Projector Arduino reports it over USB serial to the Projector PC (Linux; GNU Octave with Psychtoolbox-3), which then displays the stimulation pattern through the projector (Sony MP-CL1A; HDMI). **Widefield imaging:** the Imaging PC (Windows; MATLAB) runs WidefieldImager^23^, controls the PCO edge 5.5 sCMOS camera, receives its frames and communicates with an NI USB-6001 DAQ over USB. A Basler pupil camera is also read by the Imaging PC over USB. Trial onset and trial offset reach the DAQ digital inputs P0.0 and P0.2, and stimulus onset reaches analog input AI0. **Illumination:** WidefieldImager selects the illumination mode (blue only, violet only or alternating) through DAQ outputs P1.0–P1.2, which are wired to pins D2–D4 of the Imaging Arduino (Arduino Mega). The Imaging Arduino reads the camera’s exposure signal on A2 and drives the 470 nm (A5) and 405 nm (A7) LED drivers (Thorlabs LEDD1B with M470L5 and M405L4 LEDs) only during exposure, so each frame is lit by a single wavelength, alternating from frame to frame. **Frame assignment:** copies of the LED triggers are logged on AI1 and AI2 at 1 kHz together with AI0. Offline, they are used to assign each frame to the blue (calcium-dependent) or violet (hemodynamic reference) channel and to align frames to stimulus onset. **Other connections:** the Imaging Arduino is powered over USB by the Imaging PC, and each signal wire has a paired ground (GND) wire. The line colors are explained in the inset legend. **Abbreviations:** AI, analog input; DAQ, data acquisition device; LED, light-emitting diode; sCMOS, scientific complementary metal-oxide-semiconductor; TTL, transistor–transistor logic.

**Supplementary Fig. 3.**
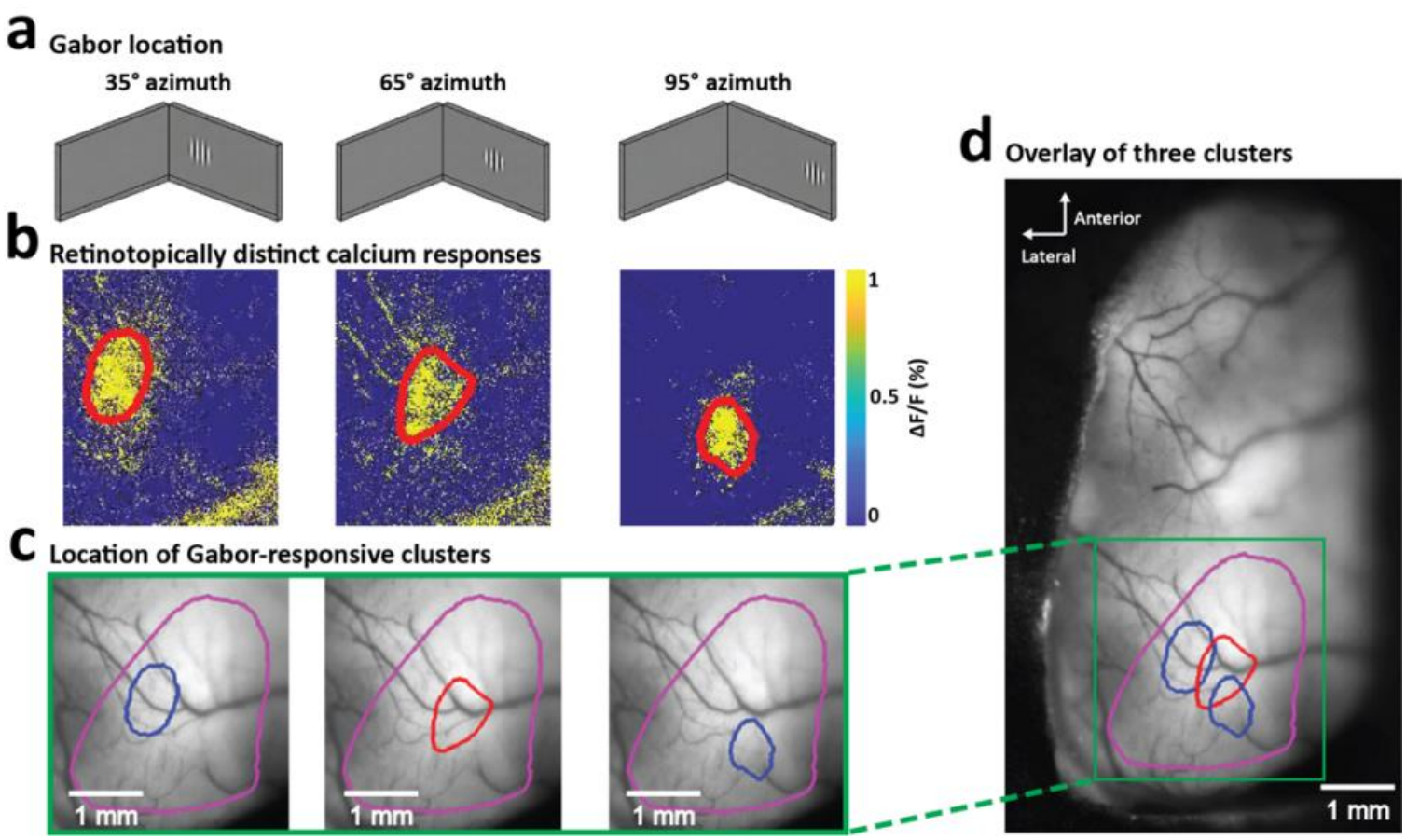
Functional mapping of visually responsive cortical regions using widefield calcium imaging. **a)** Gabor patches presented at three visual field locations (35°, 65° and 95° azimuth) across the two monitors. **b)** Calcium response maps for each stimulus condition, with the Gabor-responsive cluster outlined in red in all three maps. Color indicates ΔF/F. **c)** The same clusters outlined on the corresponding cortical vasculature images, with the magenta outline marking the V1 border. The green box and dashed lines show that these images correspond to the region marked by the green box in (d). **d)** Overlay of all three clusters within the full imaging field. Arrows indicate the anterior and lateral directions. The cluster evoked by the Gabor patch at 65° azimuth is shown in red and is the region used for patterned optogenetic stimulation in Fig. 1d, and the clusters evoked at 35° and 95° azimuth are shown in blue. Scale bars, 1 mm.

**Supplementary Fig. 4.**
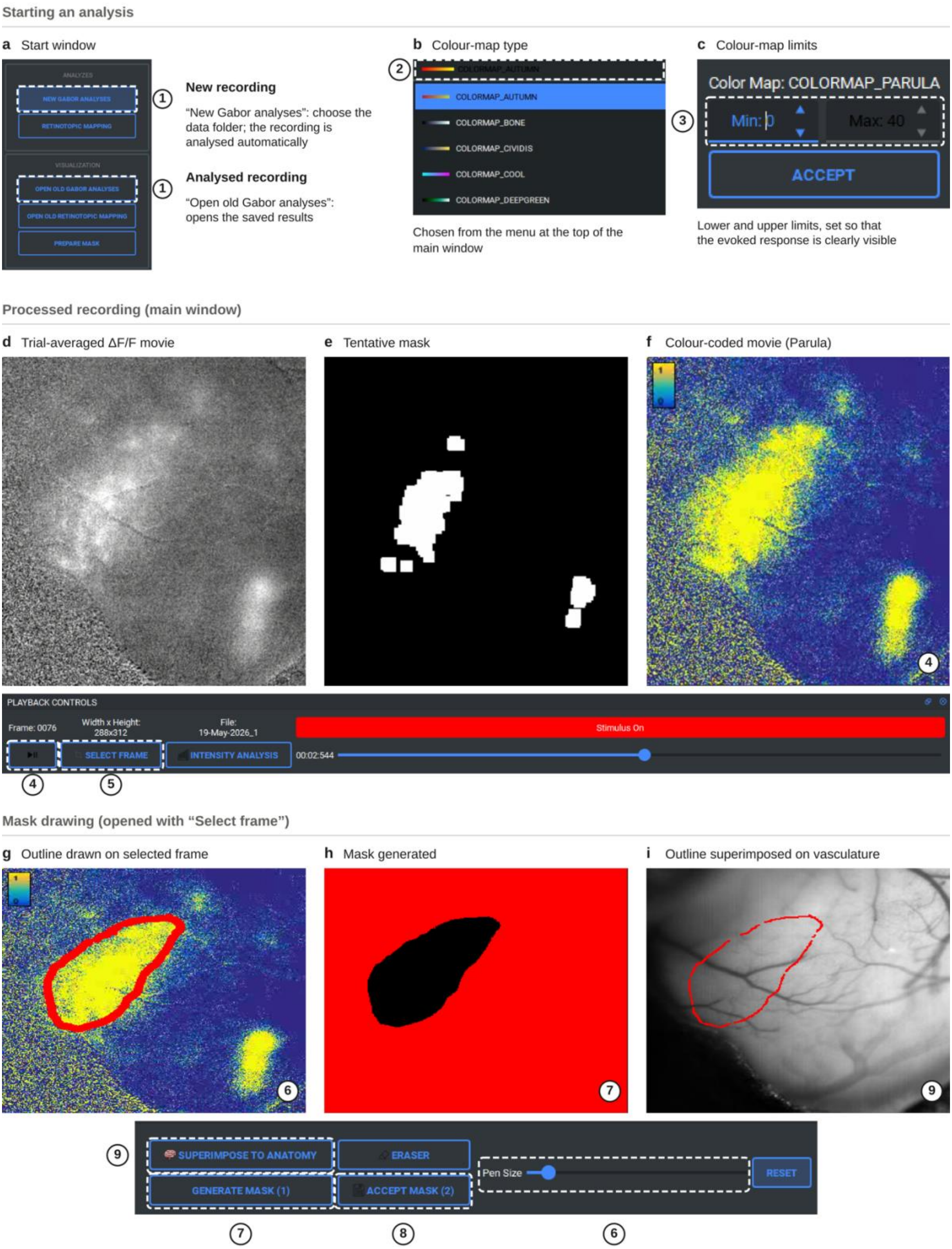
Defining Gabor-responsive regions in Calcium-Imaging-GUI. Example recording with the Gabor patch at 65° azimuth. Numbers mark the steps in order; dashed boxes mark the controls used. **a**) Start window shown when the GUI is launched. (1) For a new recording, “New Gabor analyses” asks for the data folder and analyses the recording automatically; for a recording that has already been analyzed, “Open old Gabor analyses” opens the saved results. Either option opens the main window (**d–f**). **b)** (2) The color-map type is chosen from the menu at the top of the main window. **c)** (3) A pop-up window then opens, in which the lower and upper limits of the color map are set so that the evoked response is clearly visible. **d–f)** Main window after processing. **d)** Trial-averaged ΔF/F movie. **e)** Tentative mask of the responsive area, computed automatically for each frame. **f)** The same movie displayed with the chosen color map (here Parula) within the limits set in **(c)** (color scale, top left). Below, the playback controls show the frame number, image size and recording, and a red bar marks frames during which the stimulus was on. (4) The movie is played and paused at a frame in which the evoked response is clearly visible. (5) “Select frame” opens this frame in the mask-drawing window. **g–i)** Mask-drawing window. (6) **g)** The outline of the activated area (red) is drawn with an adjustable pen; “Eraser” and “Reset” correct the drawing. (7) **h)** “Generate mask (1)” fills the outlined area (black, area of activation; red, outside). (8) “Accept mask (2)” saves the mask as a color image and as a binary image. (9) **i)** “Superimpose to anatomy” overlays the outline on the image of the cortical surface vasculature taken during the same session. Further details of the GUI are documented at https://github.com/ktakahashi2023/Calcium-Imaging-GUI.

**Supplementary Fig. 5.**
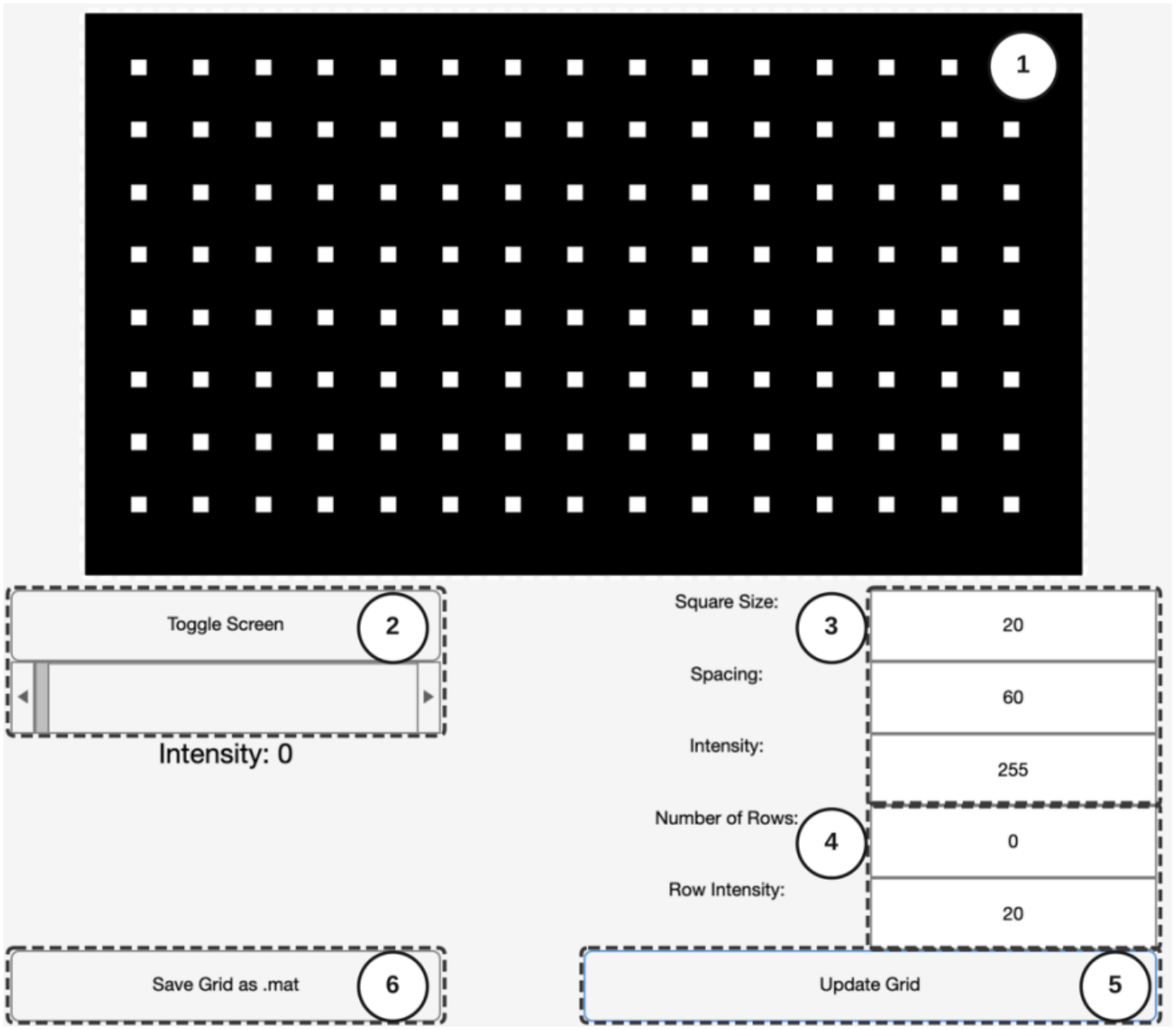
Generating the calibration grid on the Projector PC. Control window of the grid script, written in GNU Octave with Psychtoolbox-3. (1) Pattern preview: the grid as it is sent to the projector (1,280 × 720 pixels) is previewed in the window and redrawn whenever a parameter is changed. (2) Full-field illumination: “Toggle Screen” switches the projector between a black and a full-field pattern, and the slider sets its intensity (0–255); these controls were used for the illumination measurements. (3) Grid geometry: the side of each square and the gap between squares are set in projector pixels, together with the intensity of the squares. (4) Graded rows: the topmost rows of squares can optionally be given a different intensity, to check the response of the camera across the field. (5) Project the grid: “Update Grid” draws the grid with the current parameters and projects it onto the target surface, where it is imaged by the widefield camera. (6) Save the grid: “Save Grid as .mat” writes the projected pattern to a file, so that the position of every square in projector coordinates is known during registration.

**Supplementary Fig. 6.**
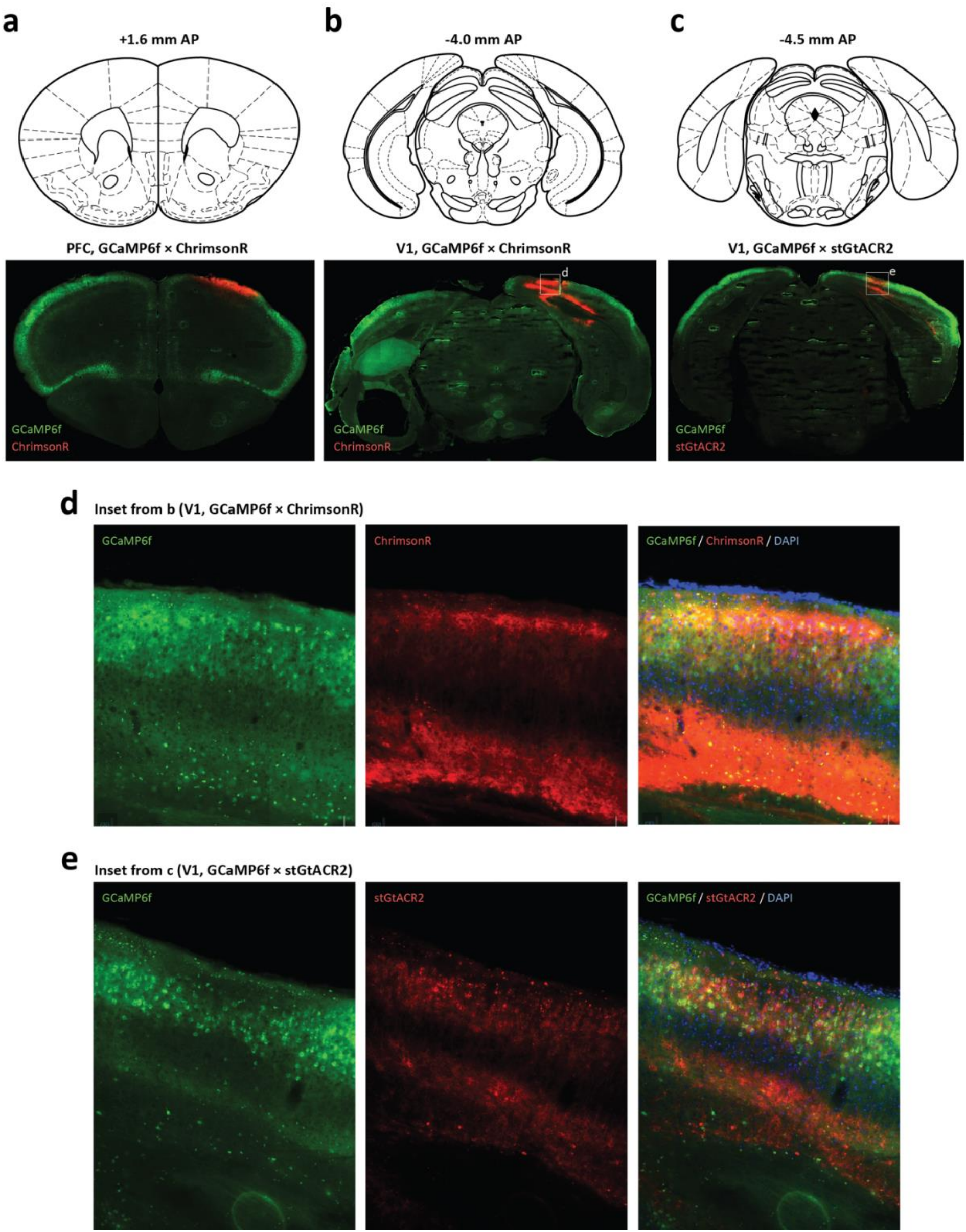
Expression of GCaMP6f and of the opsins in PFC and V1. Coronal sections from representative animals in each cohort, showing GCaMP6f (green) and opsin (red) expression. Schematics above each panel show the corresponding atlas section and its anteroposterior position relative to bregma. **a)** ChrimsonR expressed in PFC, +1.6 mm AP. **b)** ChrimsonR expressed in V1, −4.0 mm AP. **c)** stGtACR2 expressed in V1, −4.5 mm AP. GCaMP6f was expressed in Rasgrf2-2A-dCre × Ai148D mice following trimethoprim induction. Within the cortex it was largely confined to layer 2/3 and was present in both hemispheres, whereas opsin expression was restricted to a single hemisphere due to unilateral viral injection. White boxes in (*b*) and (*c*) mark the regions shown at higher magnification in (*d*) and (*e*). **d)** Inset from (*b*), showing GCaMP6f (left), ChrimsonR (middle) and the two merged with DAPI (right). **e)** Inset from *c*), showing GCaMP6f (left), stGtACR2 (middle) and the two merged with DAPI (right). Opsin expression spanned superficial and deeper layers and overlapped with GCaMP6f-expressing neurons in layer 2/3^63^

**Supplementary Fig. 7.**
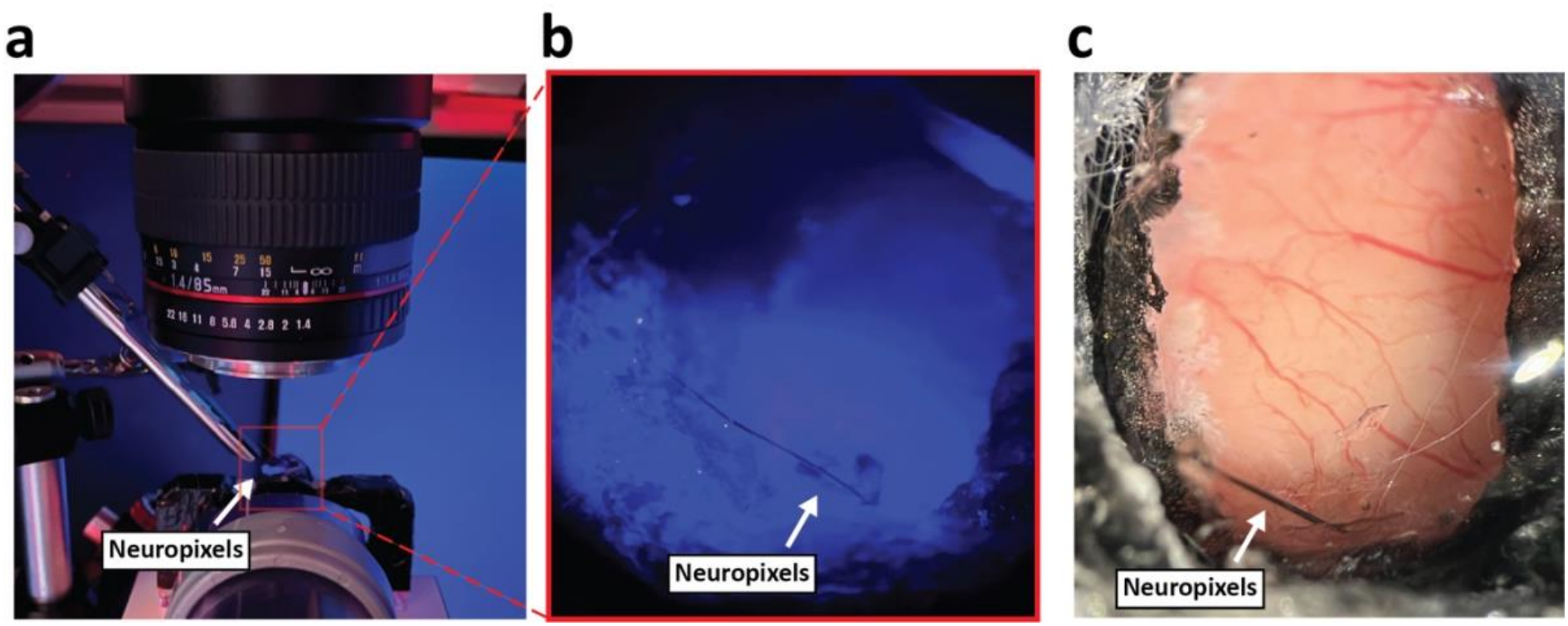
Neuropixels probe insertion for simultaneous electrophysiological recordings and projector-based optogenetic stimulation. **a)** Photograph of the experimental setup showing the Neuropixels probe inserted into the cortex at an oblique angle of approximately 45° to accommodate the large objective lens positioned above the animal. **b)** Magnified view of the probe insertion site indicated by the red box in (*a*). **c)** Representative photograph of the Neuropixels probe inserted into the cortex through the cranial window, showing the oblique insertion angle relative to the cortical surface.

**Supplementary Fig. 8.**
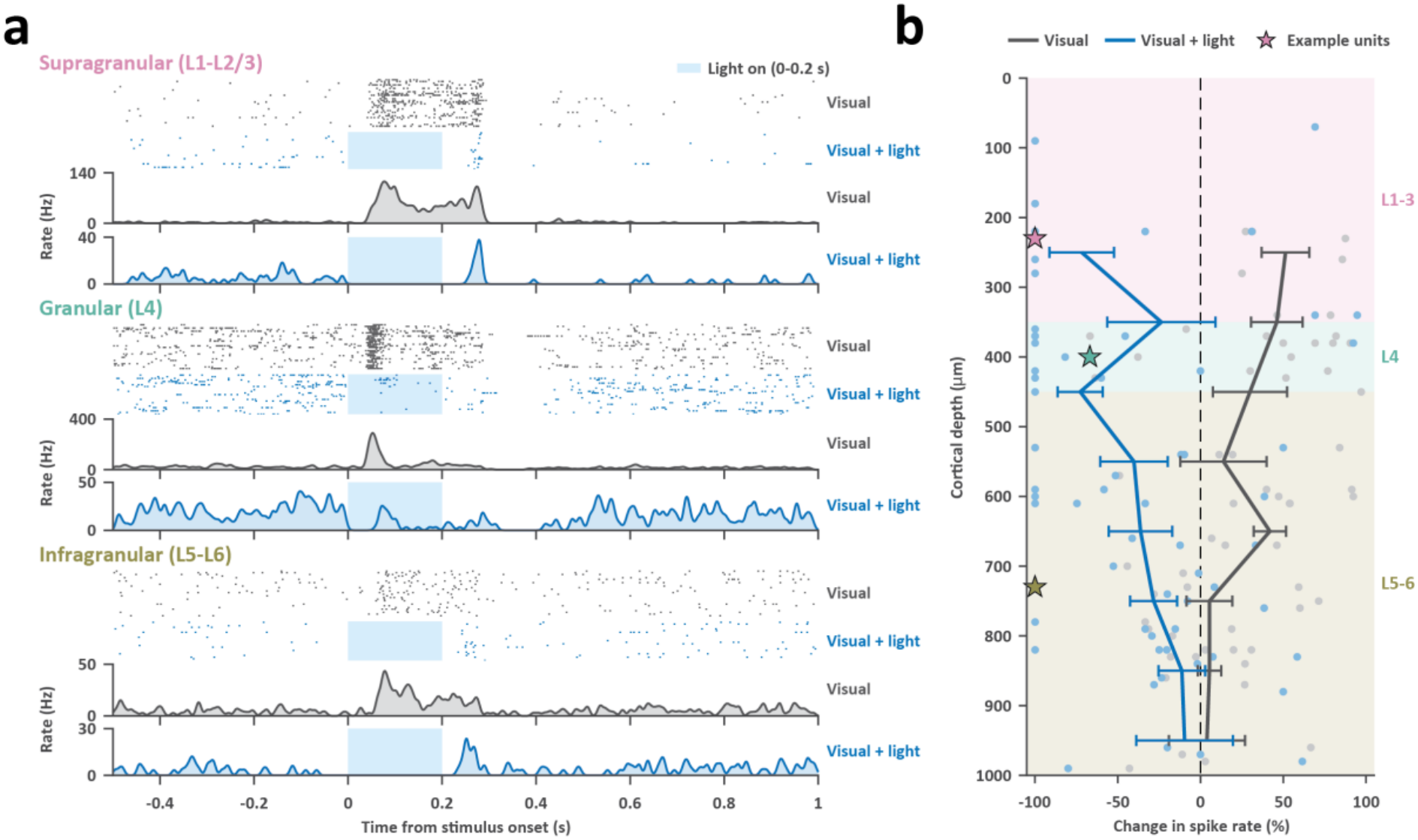
Optogenetic silencing of visually evoked responses across cortical depth. **a)** Responses of three example single units in the supragranular (top), granular (middle) and infragranular (bottom) layers of V1. For each unit, the raster plot shows spike times on individual trials for two conditions: visual stimulation only (black) and visual stimulation combined with optogenetic silencing (visual + light; blue). Below the raster plot, PSTHs show the trial-averaged firing rate for the visual stimulation condition (upper, gray) and the visual + light condition (lower, blue). The blue shading marks light delivery (0–200 ms; 473 nm), which coincided with the visual stimulus. **b)** Change in spike rate during the stimulus window (0–200 ms) relative to the pre-stimulus baseline, plotted against cortical depth, for visual stimulation alone (black) and visual stimulation with light (blue). Values range from −100 (complete silencing) to +100. Each dot is one neuron, plotted at its recording depth below the cortical surface. Lines and error bars show the mean ± SEM in 100 µm depth bins. The dashed line marks no change. Shaded bands mark the supragranular (0–350 µm, pink), granular (350–450 µm, green) and infragranular (450–1000 µm, olive) layers. Stars mark the example units shown in (*a*), plotted at their values in the visual + light condition.

**Supplementary Fig. 9.**
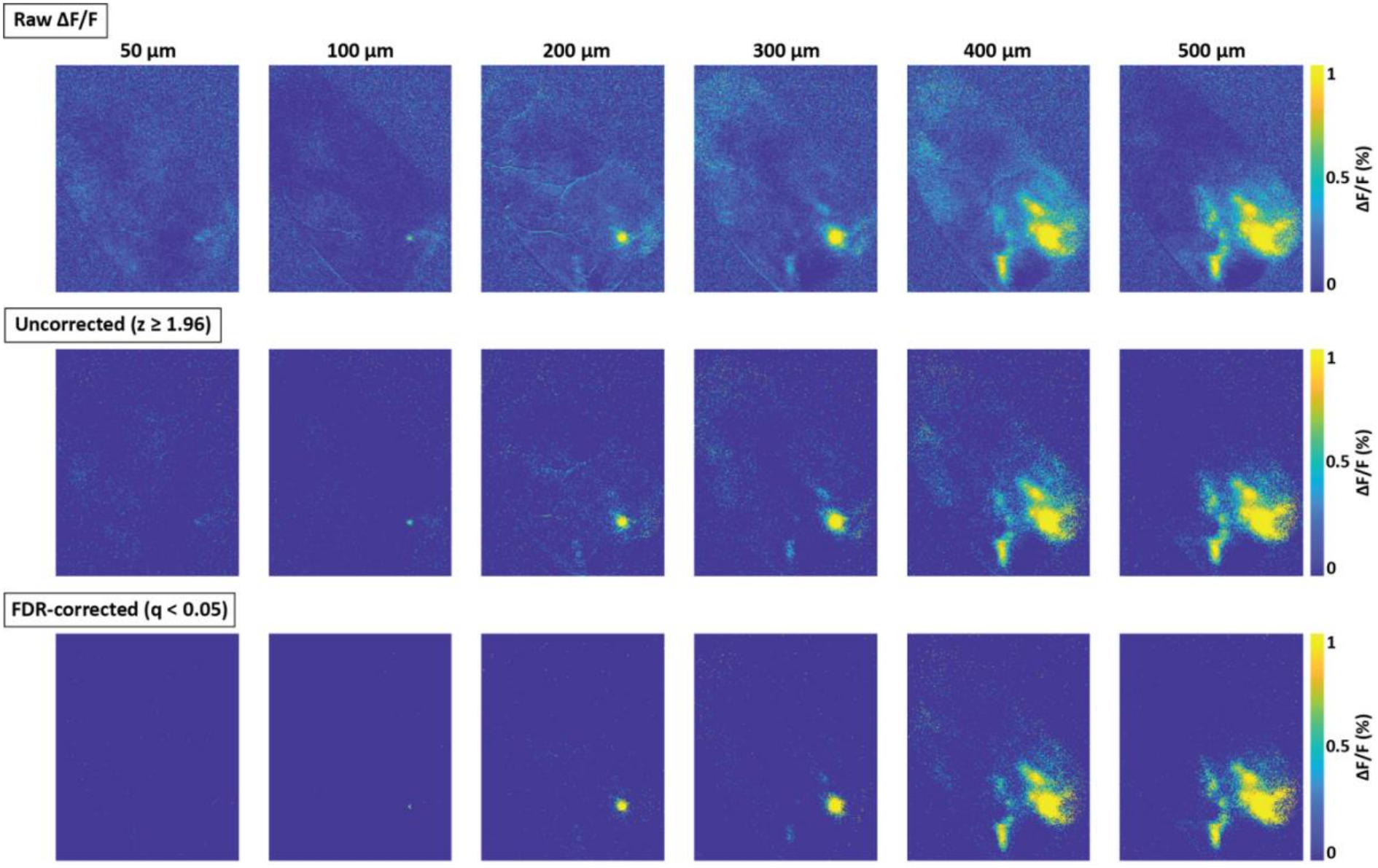
Comparison of raw, statistical thresholded and FDR-corrected optogenetically evoked activation maps. Response maps from one representative (Animal 1) recording for stimulation spot diameters of 50, 100, 200, 300, 400 and 500 µm (columns). Each map shows the mean ΔF/F over a 400-ms window after light onset (8 frames at 20 Hz), relative to a 1-s pre-stimulus baseline. **Top row, Raw ΔF/F:** all pixels, no threshold. **Middle row, Uncorrected (z ≥ 1.96):** statistical threshold without correction for multiple comparisons; only pixels whose response is at least 1.96 SD above the pixel’s baseline are shown (z score from the baseline frames; one-tailed). **Bottom row, FDR-corrected (q < 0.05):** only pixels that remain significant after Benjamini–Hochberg false discovery rate correction across all pixels of the map. Pixels that are not significant are shown in the lowest color of the scale. The color scale runs from 0 to 1% ΔF/F; values outside it are shown at the end colors.

**Supplementary Fig. 10.**
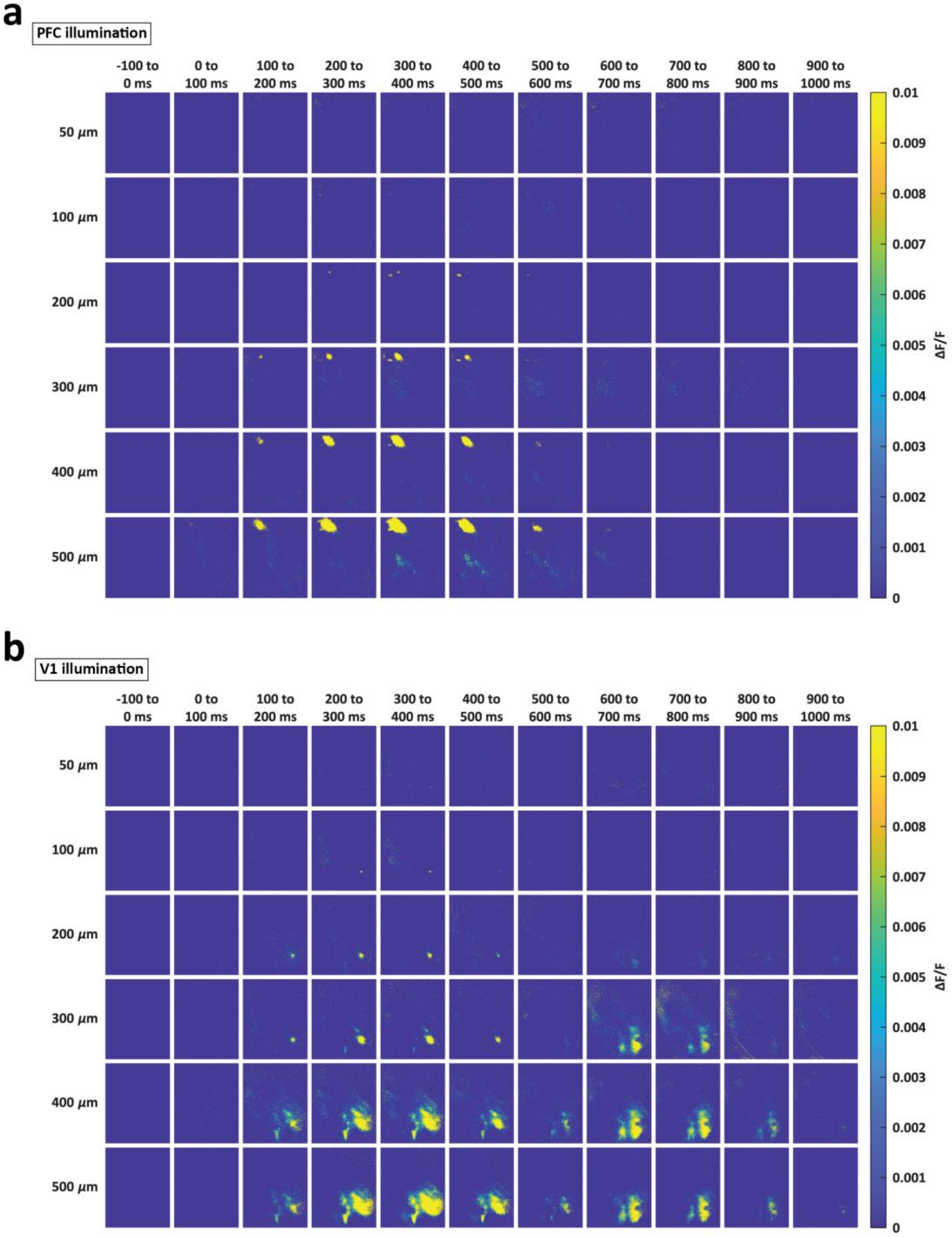
Time course of the optogenetically evoked calcium response in PFC and V1 for different illumination diameters, after FDR correction. **a)** Representative response maps from a single recording session in the PFC. **b)** Response maps from a single recording session in the V1. Each tile is a map of the mean change in fluorescence (ΔF/F) in one 100-ms time bin, relative to the baseline (mean signal over the 1 s before light onset). Pixels that did not reach significance after FDR correction are set to zero. In each panel, rows are illumination spot diameters (50, 100, 200, 300, 400 and 500 µm). Columns are consecutive 100-ms bins from −100 to 1000 ms, with the time above each column given relative to light onset (0 ms). Both panels use the same color scale (0–0.01 ΔF/F), and values above 0.01 saturate.

**Supplementary Fig. 11.**
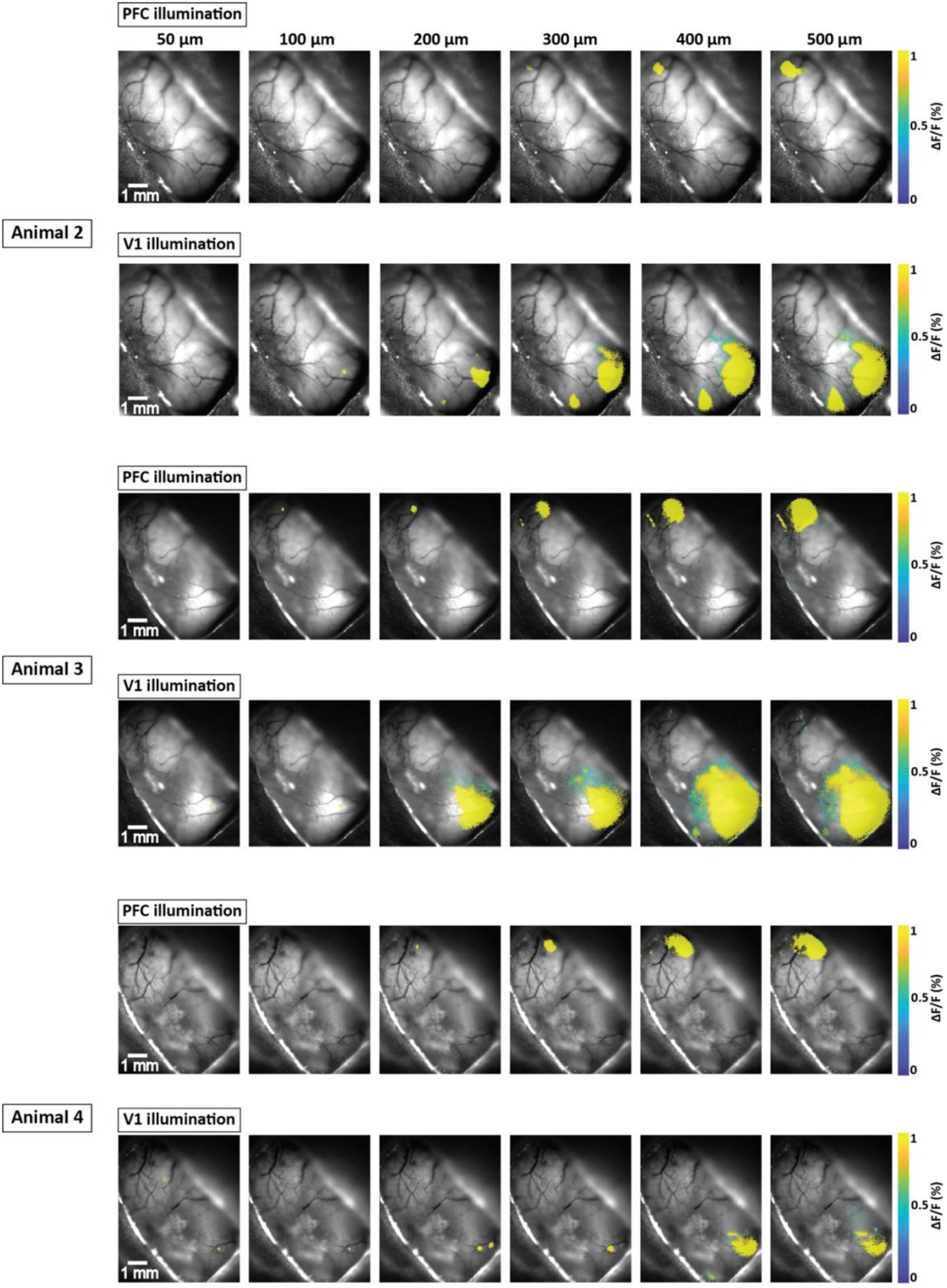
Spatial distribution of optogenetically evoked calcium responses in the remaining animals. Response maps for PFC (top) and V1 (bottom) illumination in the animals not shown in Fig. 6a, at illumination spot diameters of 50, 100, 200, 300, 400 and 500 µm. Pixels exceeding a threshold of z > 1.96 relative to baseline are displayed using the same color scale as Fig. 6a. Scale bars, 1 mm. The region-dependent difference in spatial spread described in the main text was present in every animal.

**Supplementary Fig. 12.**
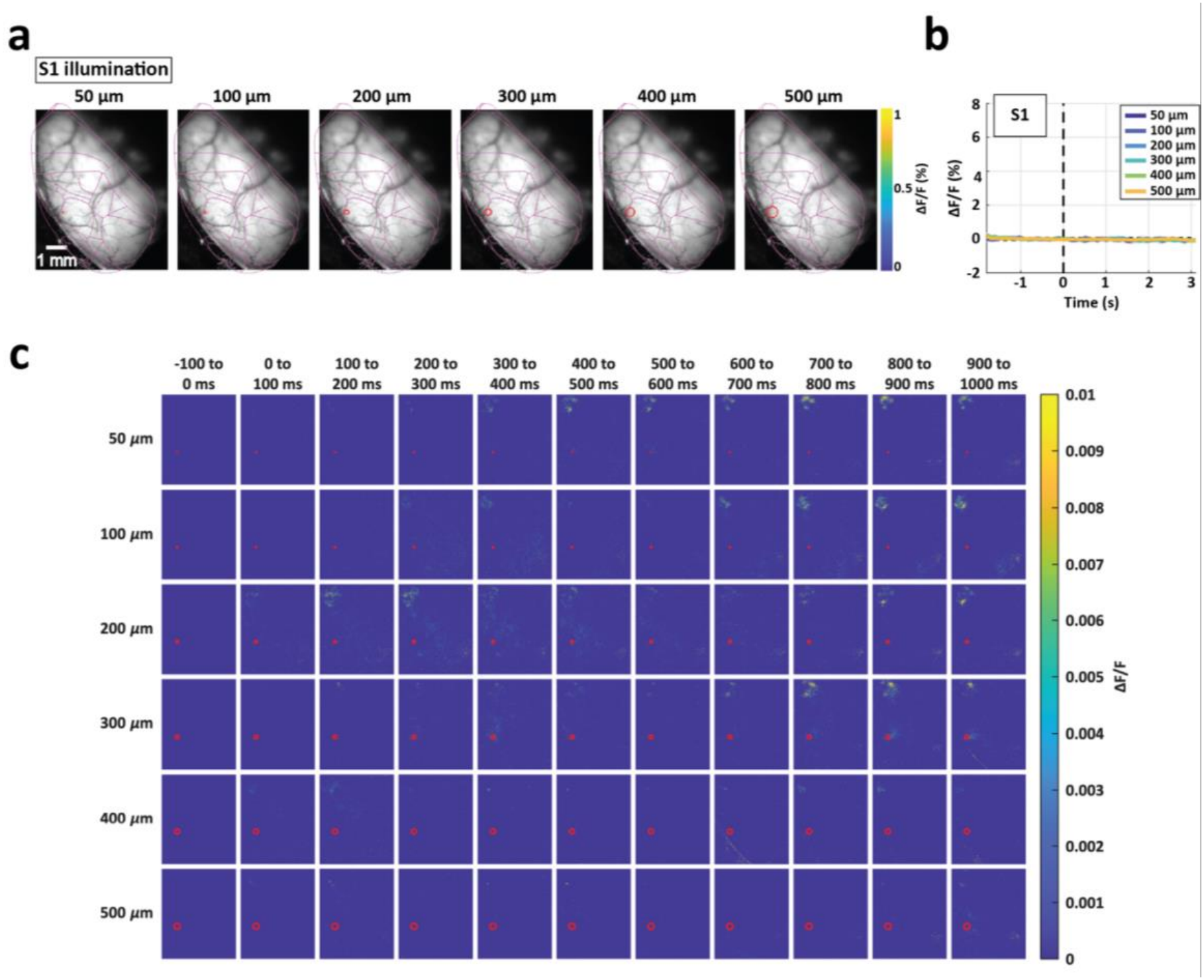
Illumination of S1, a cortical area without opsin expression, evokes no detectable fluorescence response. Response maps and time courses are shown for a representative recording session in which the illumination spot was placed in S1, as a control for light-evoked artefacts. **a)** Mean ΔF/F maps for each illumination diameter (50, 100, 200, 300, 400 and 500 µm), averaged over the illumination period and expressed relative to the baseline, defined as the mean signal over the 1 s before light onset. The red circle marks the illuminated region and is drawn to scale. Magenta contours show the atlas borders aligned to the cranial window. Scale bar, 1 mm. **b)** Mean time course of ΔF/F within the illuminated region for the same session, with one trace per illumination diameter. The dashed line marks light onset. The signal remained at baseline at every diameter. **c)** Time-resolved response maps for the same session. Rows are illumination diameters and columns are consecutive 100-ms bins from −100 to 1000 ms relative to light onset. Each tile shows the mean ΔF/F in that bin relative to the same baseline. The red circle marks the illuminated region. The color scale (0 to 0.01 ΔF/F) matches Supplementary Figs 9 and 10, and values above 0.01 saturate. No substantial fluorescence change was present at any illumination diameter or time bin.

**Supplementary Fig. 13.**
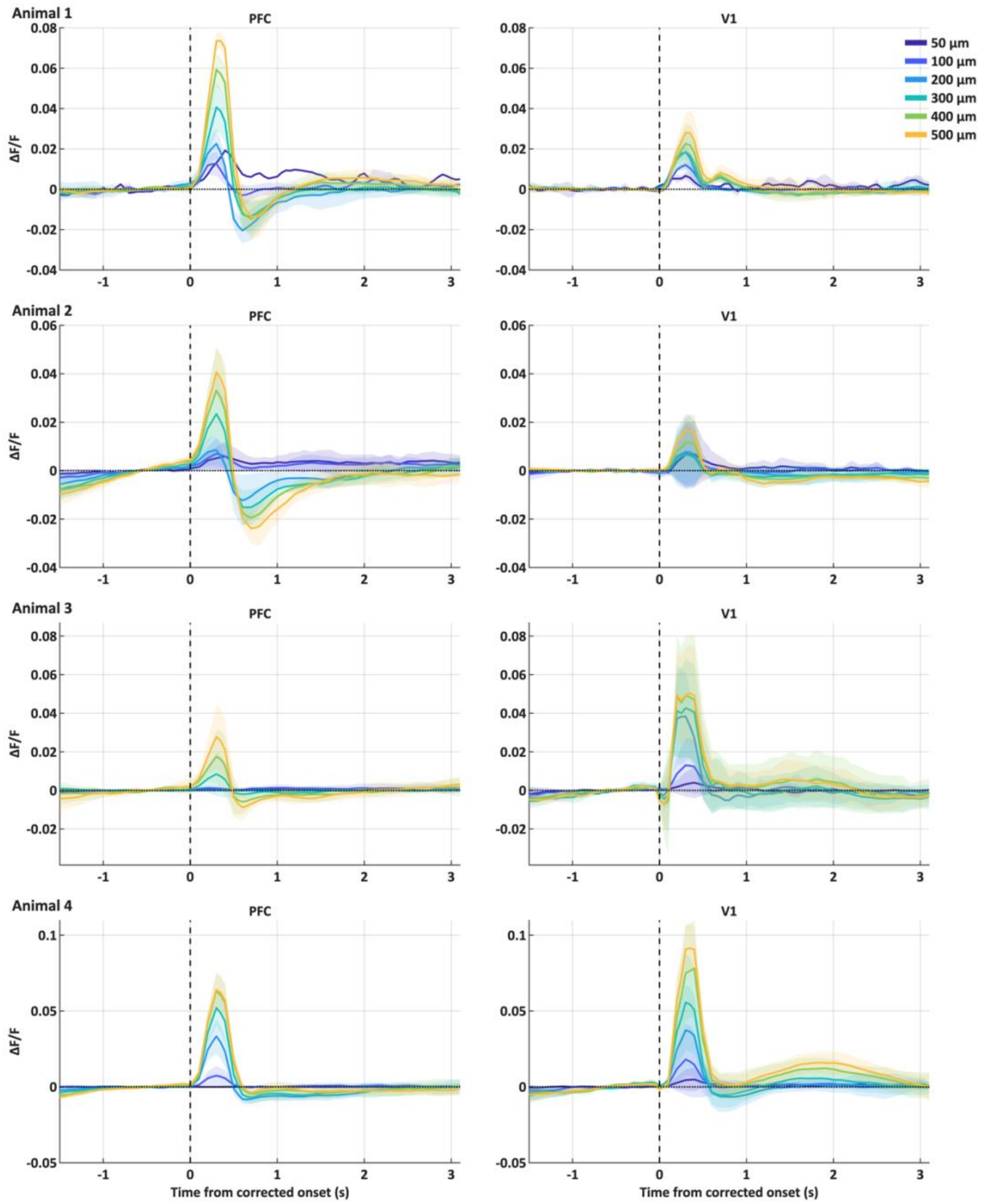
Fluorescence time courses in the illuminated region for PFC and V1 illumination, shown separately for each animal. Per-animal breakdown of the population time courses shown in Fig. 6b. Mean ΔF/F within the illuminated region is plotted as a function of time from light onset, averaged within each animal, for each of four animals (rows) and each illuminated region (columns, PFC on the left and V1 on the right). Within each panel, one trace is shown per illumination spot diameter (50, 100, 200, 300, 400 and 500 µm). Shaded areas show the standard deviation across trials. The dashed vertical line marks light onset, and the dotted horizontal line marks the baseline, defined as the mean signal over the 1 s before onset. Note that the vertical axis range differs between animals. Response amplitude increased with illumination diameter in both regions and in every animal. In PFC, the response was followed by an undershoot below baseline at the larger diameters, most pronounced in Animals 1 and 2. In V1 this undershoot was weaker or absent.

**Supplementary Fig. 14.**
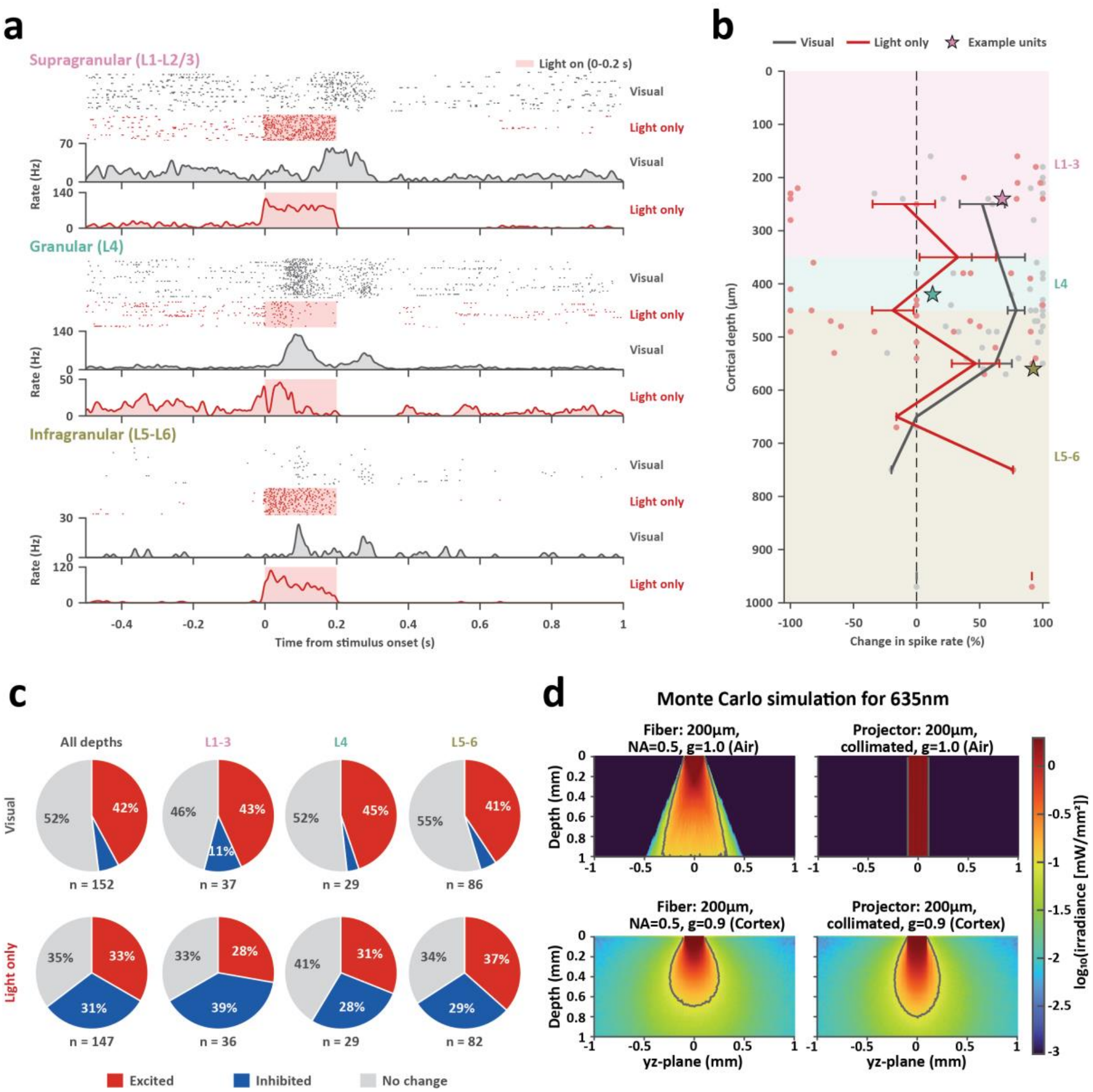
Laminar spiking responses to patterned optogenetic excitation, and simulated photon propagation for projector and fiber illumination. (**a**) Representative raster plots and peri-stimulus time histograms recorded with a Neuropixels probe in V1 expressing ChrimsonR, grouped by laminar compartment (supragranular, L1 to L2/3; granular, L4; infragranular, L5 to L6). For each compartment, the upper pair of plots shows single-trial rasters and the lower pair shows the corresponding mean firing rate, for the visual stimulus alone (black) and for projector illumination alone (red). Each raster row is one trial and each dot is one spike. The red shaded region marks the illumination period, 0 to 0.2 s relative to stimulus onset. In these examples, illumination alone drove an increase in firing in all three compartments. Note that the vertical axis range differs between compartments and between conditions. **b)** Change in spike rate as a function of cortical depth, for the session shown in (a). Each dot is one unit, for the visual stimulus alone (gray) and for projector illumination alone (red); lines show the mean ± s.e.m. in 100 µm depth bins. Change in spike rate is (FR_stim − FR_base) / (FR_stim + FR_base) × 100, computed over 0 to 0.2 s after stimulus onset relative to the 0.2 s preceding it, and is therefore bounded at ±100%. Background shading marks the laminar compartments, colored as in (a), and stars mark the three example units. The dashed line marks no change. **c)** Proportions of units excited, inhibited and unchanged, pooled across five sessions from four animals, for the visual stimulus alone (top) and for projector illumination alone (bottom), shown for all units together and separately for each laminar compartment. A unit was counted as modulated when its change in spike rate fell outside the mean ± 2 s.d. of units recorded below cortex (deeper than 1000 µm), where the illumination is not expected to drive a response; this band was derived from the visual condition and applied to both conditions. n is the number of units in each group. **d)** Monte Carlo simulation of photon propagation at 637 nm for a 200 µm optical fiber (left, NA = 0.5) and for collimated projector illumination of a 200 µm spot (right). Upper panels show propagation in air (anisotropy factor g = 1.0) and lower panels in cortical tissue (g = 0.9). Color indicates irradiance on a logarithmic scale. The black contour marks the 1.62 mW/mm² isocontour, the same value used in Fig. 5a, so that red and blue illumination can be compared at matched output power. The horizontal axis is lateral distance from the center of the illuminated spot and the vertical axis is depth below the cortical surface. In air, light leaving the fiber diverges into a cone set by its numerical aperture, whereas collimated projector illumination stays confined to the width of the spot; in tissue, scattering dominates and the two profiles become comparable.

## Supplementary Tables

**Supplementary Table 1.** Components of the integrated platform labeled in Fig. 2. Optical, behavioral and electrophysiological components, with manufacturer, model or catalogue number and key specifications. Label numbers correspond to those in Fig. 2b–d. The positions of the optical components and the distances between them are given in Supplementary Fig. 1.

| **Label** | **Panel** | **Component** | **Manufacturer** | **Model / catalogue no.** | **Specifications** |
|---|---|---|---|---|---|
| 1 | 2b | Laser projector | Sony | MP-CL1A | MEMS-based laser-scanning projector (PicoP, MicroVision); five laser diodes, 445–639 nm; 1,920 × 720 pixels; 60 Hz; HDMI input; Class 3R; beam divergence 4.5 mrad |
| 2 | 2b | Scan lens | Edmund Optics | 67-255 | Plano-aspheric singlet, N-SF5; Ø50.0 mm; EFL 30.0 mm; BBAR coating 425–675 nm; plano face towards the projector; 2.4 cm from the projector |
| 3 | 2b | Color filter | Edmund Optics | 66-092 | SCHOTT OG590 colored-glass longpass; cut-on 590 ± 6 nm; 50 × 50 × 3 mm; optional, used only for red stimulation |
| 4 | 2b | Tube lens | Edmund Optics | 49-288 | Cemented achromatic doublet, N-BAK4/N-SF10; Ø50.0 mm; EFL 300 mm; AR coating 425–675 nm; 46 cm from the scan lens |
| 5 | 2b | Blue LED | Thorlabs | M470L5 | Nominal 470 nm; GCaMP6f excitation; filtered by Chroma ET470/40x (Supplementary Table 2) |
| 6 | 2b | Violet LED | Thorlabs | M405L4 | Nominal 405 nm; hemodynamic reference; filtered by Edmund Optics 65-133 (Supplementary Table 2) |
| 7 | 2b | Dichroic mirror 1 | Edmund Optics | 87-063 | Longpass, cut-on 435 ± 4 nm; fused silica; 25.2 × 35.6 × 1.05 mm; AOI 45°. Reflects violet (405 nm) and transmits blue (470 nm) onto a shared axis |
| 8 | 2b | Dichroic mirror 2 | Edmund Optics | 84-719 | Shortpass, cut-off 500 nm ± 1%; UV-grade fused silica; Ø50.0 × 5.0 mm; specified at 0° AOI, installed at 45°. Transmits the LED light and reflects the projector light onto the shared axis |
| 9 | 2b | Dichroic mirror 3 | Edmund Optics | 47-950 | Green dichroic reflector, CWL 535 nm; 50 × 50 × 4 mm; AOI 45°. Transmits illumination to the cortex and reflects GCaMP6f fluorescence to the camera |
| 10 | 2b | Objective barrel lens | Rokinon | 85M-C | 85 mm f/1.4 aspherical photographic lens, Canon EF mount; objective of the tandem-lens pair with component 14; shared by all four optical paths |
| 11 | 2b | Flexible light shield | Custom-made | Zenodo | Flexible 3D-printed shield mounted on the objective barrel lens; blocks stray optogenetic light from reaching the eyes |
| 12 | 2b | Head-bar holder | Custom-made | doi.org/10.5281/zenodo.15577657 | Head-fixation assembly; design files published with the PDMS window protocol |
| 13 | 2b | Green emission filter | Edmund Optics | 86-963 | Hard-coated bandpass; CWL 525 ± 5 nm; FWHM 50 ± 5 nm; OD > 4 (200–1,200 nm); Ø50.0 mm; AOI 0° |
| 14 | 2b | Imaging barrel lens | Nikon | 105 mm f/2D | 105 mm f/2 photographic lens, Nikon F mount; imaging magnification 105/85 = 1.24, giving 5.26 µm of cortex per 6.5 µm pixel and a 13.4 × 11.3 mm field of view |
| 15 | 2b | Widefield camera | Excelitas PCO | pco.edge 5.5 | Front-illuminated sCMOS; 2,560 × 2,160 pixels; 6.5 × 6.5 µm pixels; sensor 16.6 × 14.0 mm; peak QE ≈ 60%; up to 100 fps at full resolution |
| 16 | 2c | Stimulus monitors | UPERFECT | — | Two 15.6-inch monitors; 1,920 × 1,080 pixels; 60 Hz; V-shaped configuration, each at 45° to the body axis |
| 17 | 2c | Micromanipulator | World Precision Instruments | M3301R; M3301L | Manual three-axis micromanipulators (right- and left-handed) on M10L magnetic stands; position the lick spouts |
| 18 | 2c | Lab jack | Fisherbrand | 11507023 | 170 × 160 mm; vertical positioning of the animal |
| 19 | 2c | Support stick | Custom-made | — | Supports the lick-spout assembly |
| 20 | 2c | Lick camera | Logitech | C310 (960-001065) | HD webcam, 1,280 × 720 pixels, USB; monitors lick-spout positioning in real time |
| 21 | 2c | Lick spouts | Custom-made | — | Dual spouts for left and right behavioral responses |
| 22 | 2c | Piezoelectric sensors | Ekulit (via Reichelt) | EPZ-27MS44W | Wired piezo element, 4.4 kHz, 200 Ω; lick detection, one per spout |
| 23 | 2c | Water tube | Universal Biologicals | 761804 | Versitec silicone tubing; 1.5 mm inner diameter, 3.0 mm outer diameter; carries milk from the syringe to the lick spouts |
| 25 | 2c | Solenoid pinch valve | Cole-Parmer | VapLock 075P2NC24 | Two-way normally closed pinch valve, 24 V DC; gates reward delivery under Arduino control |
| 26 | 2c | Pupil camera | Basler | acA1920-150um | Infrared-sensitive camera for pupillometry and orofacial monitoring |
| 27 | 2c | Infrared illuminator | Sygonix | 1326052 (Conrad) | 850 nm, 48 IR LEDs, 12 V DC; pupil illumination without visible light |
| 29 | 2d | Micromanipulator | World Precision Instruments | M3301 | Manual three-axis micromanipulator on an M10L magnetic stand; positions and inserts the Neuropixels probe |
| 30 | 2d | Neuropixels probe | IMEC | PRB_1_4_0480_1_C (1.0); NP2014 (2.0) | Neuropixels 1.0 used for all recordings; Fig. 2d also illustrates a Neuropixels 2.0 insertion |

*Em dash, not applicable.*

**Supplementary Table 2.** Additional hardware. Control, acquisition, optical, surgical and fabrication hardware used in the study that is not labeled in Fig. 2.

| **Category** | **Component** | **Manufacturer** | **Model / catalogue no.** | **Specifications / use** |
|---|---|---|---|---|
| Control | Master PC | Gigabyte | BRIX GB-BRR5-4500-BWEK | Ubuntu 20.04; runs the behavioral task and visual stimuli |
| Control | Projector PC | Dell | Optiplex 7010 | Ubuntu 20.04; drives the projector over HDMI |
| Acquisition | Imaging PC | HP | Elite Tower 800 G9 | Windows 11; runs WidefieldImager |
| Acquisition | Neuropixels PC | bluechip | BUSINESSline (Individual M AMB i7-11700) | Windows; runs the Open Ephys GUI |
| Control | Master microcontroller | Arduino | Mega | Trial-start, stimulus-onset and trial-end TTL pulses; 8-bit trial code |
| Control | Projector microcontroller | Arduino | Mega | Reads stimulus-onset TTL; USB serial to the Projector PC |
| Control | LED microcontroller | Arduino | Mega | LEDswitcher firmware; alternates the blue and violet LEDs per exposure |
| Control | Lick/reward microcontroller | Arduino | Uno | Reads the piezo sensors and drives the solenoid valve |
| Acquisition | Data acquisition device | National Instruments | USB-6001 | Four analog channels at 1 kHz; digital trial triggers; illumination mode |
| Acquisition | Connector block | National Instruments | BNC-2110 | Carries the 8-bit trial code to the Neuropixels PC |
| Optics | LED driver | Thorlabs | LEDD1B | T-Cube LED driver, 1,200 mA; one per LED |
| Optics | Blue excitation filter | Chroma | ET470/40x | 470/40 nm bandpass (450–490 nm); paired with the 470 nm LED |
| Optics | Violet excitation filter | Edmund Optics | 65-133 | 405/10 nm bandpass; Ø25 mm; OD ≥ 4; paired with the 405 nm LED |
| Optics | Blue laser diode | Nichia (via Opt Lasers) | NDB7675 (SKU 002392) | 462 nm, 1.4 W, TO-5; fiber-coupled source for optogenetic inhibition |
| Optics | Red laser diode | Ushio (via Opt Lasers) | HL63283HD (SKU 001549) | 637 nm, 1.2 W, TO-5; fiber-coupled source for optogenetic excitation |
| Optics | Laser diode driver | Opt Lasers | LPLDD-5A-12V (SKU 001016) | Single-channel, 0–5 A, 3.3–12 V; drives both laser diodes |
| Optics | Laser collimator | Opt Lasers | Collimator 638 nm (SKU 001101) | Mounted triplet lens, EFL 8 mm; couples the diode output into the fiber |
| Optics | Optical fiber | Thorlabs | FP200URT | Multimode, 200 µm core, NA 0.50, high-OH |
| Surgery | Head bar and holder | Custom-made | doi.org/10.5281/zenodo.15577657 | Design files published with the PDMS window protocol |
| Surgery | Protective ring and cover | Custom-made | doi.org/10.5281/zenodo.15577657 | 1.8 cm diameter, 0.3 mm thick; protects the window between sessions |
| Surgery | Microinjector | Drummond Scientific | Nanoject II (490007-164) | Viral injections, 23 nL per depth |
| Surgery | Glass capillaries | Drummond Scientific | 3-000-203-G/X | Pulled to a tip diameter of ~100 µm |
| Surgery | Stereotaxic frame | Multi Channel Systems | 751810 | Positions the microinjector and the probe |
| Surgery | Drill tips | Hager & Meisinger | 310204001001009 (0.9 mm); 310204001001005 (0.5 mm) | Outlining and thinning the skull |
| Surgery | Needle | BD Microlance 3 | 304000 | 30 gauge; incision in the PDMS window for injection |
| Surgery | Haemostatic gelatin sponge | Ferrosan Medical Devices | MS0005 (Spongostan Dental) | Controls bleeding during the craniotomy |
| Surgery | Absorbent swabs | Questalpha | 31602 (Sugi sponge points) | Craniotomy |
| Surgery | Isoflurane vaporiser | Eickemeyer | 213261 | Anaesthesia |
| Fabrication | Petri dishes | Greiner Bio-One; Eurofysica | 639102 (145 × 20 mm); 016610 (90 × 16 mm) | PDMS mixing and casting |
| Fabrication | Vacuum pump | BILTEC | BT115VM | Degassing the PDMS mixture |
| Fabrication | Vacuum dome | Kartell | 8 L | Degassing the PDMS mixture |
| Histology | Cryostat | Leica Biosystems | CM3050 S | 50 µm coronal sections; chamber −29 °C, specimen −23 °C |
| Histology | Fluorescence microscope | Olympus | SLIDEVIEW VS200 | Imaging of the stained sections (Supplementary Fig. 6) |

**Supplementary Table 3.** Software. Operating systems, programming environments, and acquisition, stimulus-generation, registration and analysis software, with versions and the figure or Methods section in which each is used. All custom code is available in the online repository (see Data and code availability).

| **Category** | **Software / package** | **Version** | **Purpose** | **Figure / section** |
|---|---|---|---|---|
| Operating system | Ubuntu | 20.04 | Master PC and Projector PC | Fig. 2e |
| Operating system | Windows | 11 | Imaging PC and Neuropixels PC | Fig. 2e |
| Programming environment | MATLAB | R2022b | Widefield acquisition; response maps; convex-hull and ellipse analysis | Fig. 2e; Figs. 4, 6; Methods |
| Programming environment | GNU Octave | 5.2.0 | Visual stimuli, projector control and behavioral control | Fig. 2e; Methods |
| Programming language | Python | 3.10; 3.11 | 3.10 for retinotopic mapping; 3.11 for imaging analysis and registration | Fig. 2f; Fig. 3; Methods |
| Programming environment | R | 3.5.1 | Behavioral statistics (one-way ANOVA, Tukey HSD) | Fig. 5d; Methods |
| Acquisition | WidefieldImager | — | Widefield image acquisition in MATLAB; github.com/churchlandlab/WidefieldImager | Fig. 2e; Methods |
| Acquisition | Open Ephys GUI | v0.6.6 | Neuropixels acquisition with synchronized TTL inputs | Fig. 2e; Methods |
| Firmware | LEDswitcher | — | Arduino Mega; alternates blue and violet LEDs (WidefieldImager repository) | Fig. 2e; Methods |
| Firmware | Custom Arduino firmware | Custom | Trial triggers, projector synchronization, lick detection and reward control | Fig. 2e; Methods |
| Stimulus generation | Psychtoolbox-3 | 3.0.19 | Visual stimulus and projector pattern presentation in Octave | Fig. 2e; Methods |
| Stimulus generation | PsychoPy | 2023.1.2 | Retinotopic mapping stimuli | Methods |
| Stimulus generation | WarpedVisualStim | 3.0.1 | Spherical warping of the retinotopic mapping stimulus | Methods |
| Octave package | instrument-control | 0.9.3 | Serial communication in the projector control scripts | Fig. 2e |
| Octave package | image | 2.14.0 | Mask handling in the projector control scripts | Fig. 2e |
| Pattern generation | Custom Octave scripts | Custom | Calibration grid and optogenetic mask presentation | Fig. 2e; Fig. 3; Supplementary Fig. 5 |
| Analysis GUI | Calcium-Imaging-GUI | Custom | Channel separation, ΔF/F, hemodynamic correction, ROI selection and mask generation | Fig. 2f; Supplementary Fig. 4 |
| Data import | wfield | — | Reading the analog recording files | Methods |
| Image registration | Custom Python registration script | Custom | Affine registration and thin-plate-spline projector calibration | Fig. 2f; Fig. 3 |
| Python library | OpenCV | — | estimateAffine2D with RANSAC for landmark-based registration | Fig. 3 |
| Python library | scikit-image | — | Image registration and warping | Fig. 3 |
| Simulation | mcxyz.c | 22 July 2019 (patched) | Monte Carlo photon transport in ANSI C (Jacques, Li and Prahl; omlc.org/software/mc/mcxyz); patched to add a divergent-fiber launch mode | Fig. 5a; Supplementary Fig. 14d |
| Electrophysiology processing | Neuroline | — | Modular preprocessing and spike-sorting pipeline (https://gitlab.com/csnlab/neuroline) | Methods |
| Electrophysiology processing | SpikeInterface | — | Preprocessing and spike-sorting interface | Methods |
| Spike sorting | Kilosort4 | — | Spike sorting of the action-potential band | Methods |
| Atlas | Allen Mouse Brain Atlas | — | Cortical region boundaries overlaid on the response maps | Fig. 6a; Supplementary Fig. 12 |

**Supplementary Table 4.** Reagents and materials. Animals, viral vectors, reagents and consumables, with supplier and catalogue number.

| **Category** | **Material** | **Supplier** | **Catalogue no.** | **Specifications / use** |
|---|---|---|---|---|
| Animals | Rasgrf2-2A-dCre × Ai148D mice | The Jackson Laboratory | 022864; 030328 | C57BL/6J background; GCaMP6f in layer 2/3 cortical neurons after trimethoprim induction |
| Viral vector | AAV9-CaMKIIα-ChrimsonR-mScarlet-Kv2.1 | Addgene | 124651 | Optogenetic excitation; PFC and V1; 1 × 10<sup>13</sup> vg/mL, diluted 1:1 with saline. Plasmid deposited by C. Harvey (Chettih and Harvey, 2019) |
| Viral vector | AAV1-CaMKIIα-stGtACR2-FusionRed | Addgene | 105669 | Optogenetic inhibition; V1; 1 × 10<sup>13</sup> vg/mL, diluted 1:1 with saline. Plasmid deposited by O. Yizhar (Mahn et al., 2018) |
| Reagent | Trimethoprim | Sigma-Aldrich | T883-5G | 300 mg/kg i.p.; dissolved in DMSO at 250 mg/mL |
| Reagent | Saline (0.9% NaCl) | Fresenius Kabi | 1310221 | Viral dilution; subcutaneous fluid during surgery |
| Window fabrication | Silicone elastomer base and curing agent | Dow | SYLGARD 184 (1060040_S1) | Mixed 10:1; cured to 300–400 µm sheets |
| Surgery | Isoflurane | Zoetis | B506 | 4–5% induction; 1.5–2% maintenance |
| Surgery | Lidocaine 2% | Dechra | REG NL 8632 | Local anaesthesia at the incision site |
| Surgery | Carprofen | Dechra | REG NL 112210 | 5–10 mg/kg s.c.; analgesia during surgery and for five days after |
| Surgery | Dexamethasone | Schnelldorf Distribution | PHR1768-1G | 8 mg/kg i.m. before the craniotomy |
| Surgery | Enrofloxacin | Bayer Animal Health | E110564 (Baytril) | Antibiotic, for five days after surgery |
| Surgery | Eye ointment | Dechra | 321/00/12PUVPT (Lubrithal) | Prevents corneal drying under anaesthesia |
| Surgery | Povidone-iodine | Mylan | RVG 01331 (Betadine) | Disinfection of the surgical site |
| Surgery | Adhesive | Henkel | 5410091669058 (Pattex Ultra Gel) | Head-bar and PDMS window fixation |
| Surgery | Dental cement | Sun Medical | K058E | Head-bar and PDMS window fixation |
| Surgery | Dental acrylic | Kemdent | ACR920 (Simplex Rapid) | Head-bar fixation |

**Supplementary Table 5.**
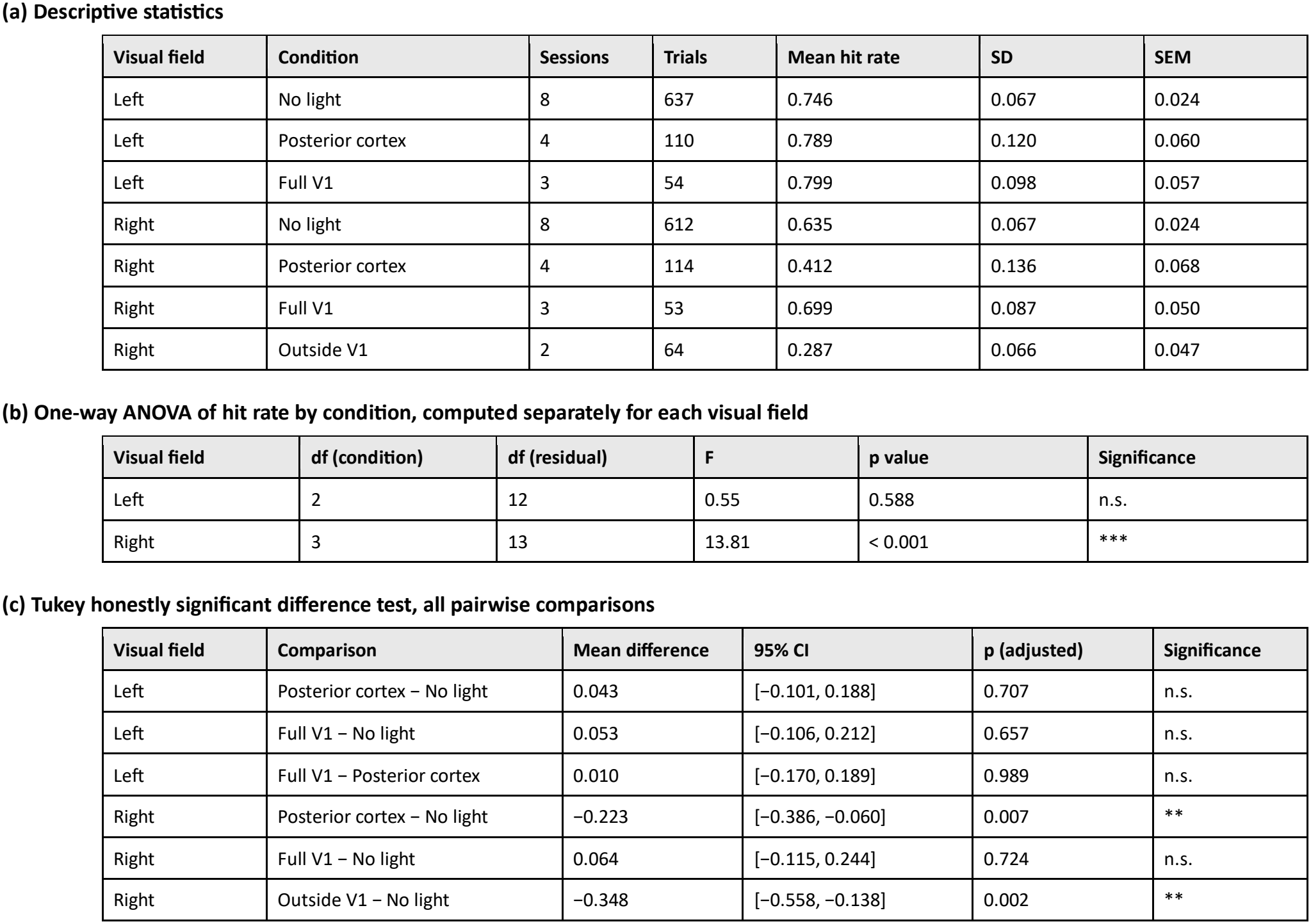
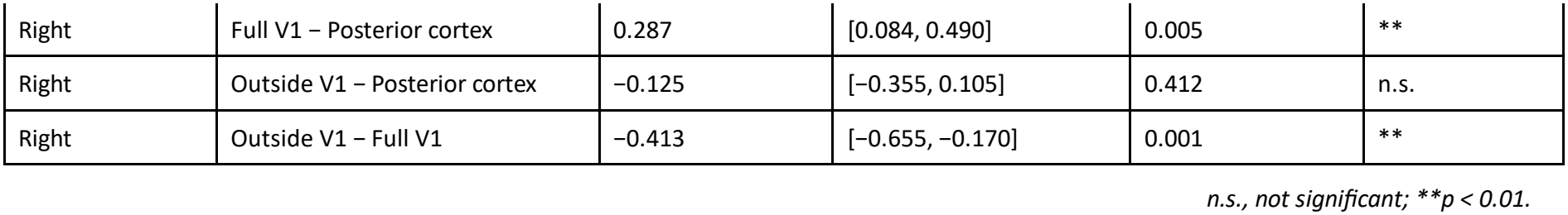
Statistics for the behavioral experiment (Fig. 5d). Hit rates during the left–right Gabor discrimination task under four illumination conditions, from one pilot mouse over eight sessions. Each illumination pattern was tested in a subset of those sessions, so the number of sessions differs between conditions. Hit rates were compared within each visual field by one-way ANOVA on session hit rates, followed by Tukey’s honestly significant difference test. Analyses were performed in R (see Data and code availability).

## Notes

https://github.com/ktakahashi2023/Widefield-Patterned-Optogenetics

https://github.com/ktakahashi2023/Calcium-Imaging-GUI

### Competing Interest Statement

The authors have declared no competing interest.

